# Selective degradation restricts LINE-1 reverse transcriptase activity

**DOI:** 10.64898/2026.12.09.772730

**Authors:** Marta Seczynska, Michel Hendel, Maximilian Seidel, Olive Redman, Shota Amano, Jennifer J. Schwarz, Mikhail Savitski, Tomoichiro Miyoshi, George E. Ghanim, Szymon Juszkiewicz, Lars M. Steinmetz

## Abstract

LINE-1 (L1) retrotransposon has generated more than 30% of the human genome through the activity of its reverse transcriptase, ORF2p. ORF2p, however, is among the most elusive proteins in human cells. Even in cancer, where L1 is active and ORF1p accumulates to high levels, ORF2p is largely undetectable. Yet ORF2p-derived peptides are presented on MHC class I, indicating that ORF2p is synthesized but rapidly degraded. Here, through a genome-wide CRISPR screen, we identify PJA2 as the E3 ubiquitin ligase that targets ORF2p for proteasomal degradation, and USP9X as the deubiquitinase that stabilizes PJA2. PJA2 selectively targets ORF2p outside the L1 ribonucleoprotein particle (RNP), while ORF2p within the RNP is protected by ORF1p. Loss of PJA2 sensitizes cells to ORF2p toxicity and increases *Alu* mobilization, while leaving L1 retrotransposition unaffected. Our data support an assembly-gated mechanism that mitigates the hazard of ORF2p, identify PJA2 as an *Alu*-selective restriction factor and nominate a candidate route for the generation of ORF2p-derived MHC class I peptides in cancer.

## Main Text

More than 30% of the human genome derives from LINE-1 (L1), a retrotransposon that copies its RNA into new genomic locations by reverse transcription. Although most L1 copies are inactive, an estimated 80-100 loci remain retrotransposition-competent, with only a small subset highly active *in vivo* (*1*). Their ongoing retrotransposition is mutagenic and contributes to numerous genetic diseases (*2*), drives cancer progression (*3*, *4*), and is linked to age-related inflammation (*5*, *6*).

L1 is the only active and autonomous transposon in humans. L1 encodes two proteins from a single bicistronic mRNA that mediate its mobility: ORF1p, a nucleic acid chaperone (*7*), and ORF2p, an endonuclease (EN) (*8*) and reverse transcriptase (RT) (*9*). ORF2p co-translationally binds its encoding L1 mRNA and forms a ribonucleoprotein particle with many copies of ORF1p (*10–12*). ORF2p generates new L1 insertions through a ‘copy-and-paste’ mechanism, nicking genomic DNA to prime reverse transcription of the L1 mRNA (*13*). Despite the strong *cis* preference conferred by co-translational RNP assembly (*11*, *14*), ORF2p lacks intrinsic sequence specificity for its RNA substrate and can therefore mobilize other polyadenylated RNAs, including *Alu*, SVA, and cellular mRNAs (*15–17*).

Beyond retrotransposition, ORF2p itself is harmful to cells (*18*, *19*). Its endonuclease nicks genomic DNA, generating breaks that outnumber completed insertions (*20*), while its reverse transcriptase produces cytosolic cDNA (*5*) and RNA:DNA hybrids that drive interferon production through cGAS-STING (*21*). Accordingly, cells restrict L1 and ORF2p through epigenetic silencing, including promoter DNA methylation (*22–24*) and HUSH-mediated chromatin repression (*25*, *26*), post-transcriptional restriction of L1 mRNA (*27–31*), and inefficient translation of ORF2p from the bicistronic transcript (*32*).

L1 is reactivated across many cancers, where ORF1p accumulates to high levels (*33*, *34*) but ORF2p remains nearly undetectable (*12*, *35*). Nonetheless, ORF2p-derived peptides are presented on MHC class I (*36*), indicating that ORF2p is synthesized and processed despite its exceptionally low abundance. This raises the possibility that protein degradation contributes to ORF2p scarcity, but the mechanisms controlling its stability remain unknown. Here, through a genome-wide screen, we identify the E3 ubiquitin ligase PJA2 that targets ORF2p for proteasomal degradation and show that it acts selectively on ORF2p outside the L1 ribonucleoprotein particle.

### Epigenetic silencing and inefficient translation do not fully explain low ORF2p abundance

To assess whether known mechanisms account for the exceptionally low cellular ORF2p levels, we expressed ORF2p from a monocistronic construct driven by the strong spleen focus-forming virus (SFFV) promoter in HUSH-deficient cells (**Fig. 1A**). This setup removes known constraints on ORF2p expression: the SFFV promoter lacks sequences required for DNA methylation, the HUSH-deficient background eliminates chromatin silencing, and the monocistronic transcript bypasses inefficient translation. Even under these conditions, ORF2p-GFP increased GFP fluorescence only ∼9-fold over cells without a reporter, whereas the ORF1p-GFP control increased ∼1560-fold (**Fig. 1A**). ORF2p therefore remains poorly expressed, even when key epigenetic and translational barriers are absent, implying that additional mechanisms limit its abundance.

**Figure 1:**
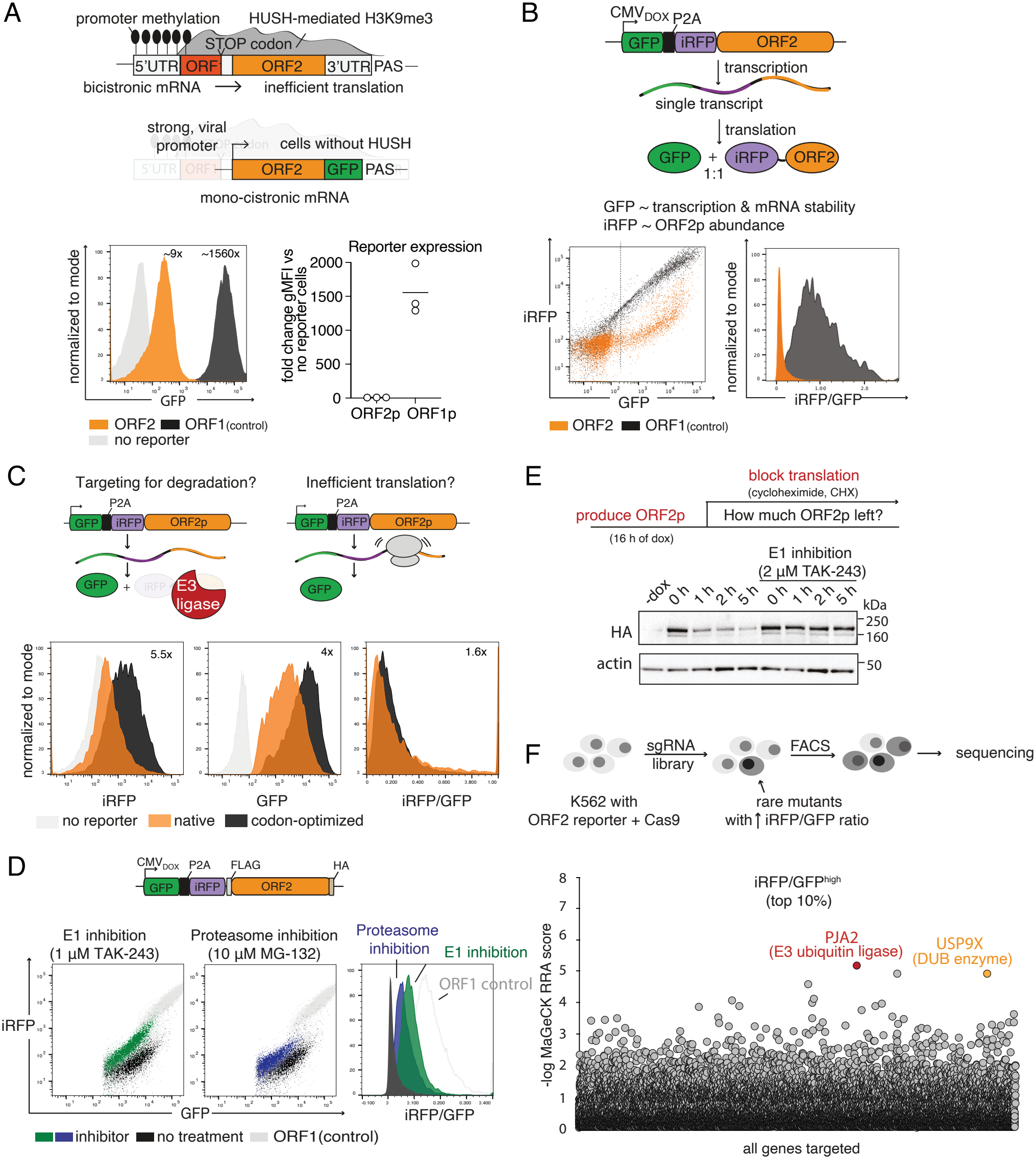
Genome-wide CRISPR screen identifies regulators of LINE-1 ORF2p abundance. **(A)** Top: schematics of known mechanisms restricting ORF2p expression from a full-length L1 element (upper) and of the monocistronic construct designed to bypass these constraints, expressing codon-optimized ORF2 from an SFFV promoter in HUSH-deficient cells (lower). Bottom left: flow cytometry histograms of GFP fluorescence in HEK293T cells stably expressing ORF1p-GFP or ORF2p-GFP. Numbers indicate fold change in gMFI relative to cells without a reporter. Bottom right: quantification across n=3 biological replicates. **(B)** Top: schematic of the GFP-P2A-iRFP-ORF2p dual-fluorescence reporter, in which GFP and iRFP-ORF2p are co-translated from a single transcript and separated by ribosomal skipping at the P2A sequence. Bottom: flow cytometry dot plots of iRFP versus GFP fluorescence for the ORF2p and ORF1p reporters transiently transfected into HEK293T and induced with doxycycline for 14 h (left). Dotted line indicates the GFP threshold used to define GFP-positive (transfected) cells. Histograms of the iRFP/GFP ratio in cells expressing the ORF2p or ORF1p reporter (right). **(C)** Top: schematic of two mechanisms that could account for the reduced iRFP/GFP ratio for ORF2p reporter: degradation or problematic translation of the iRFP-ORF2p fusion. Bottom: histograms of iRFP, GFP and iRFP/GFP ratio in HEK293T stably expressing the reporter with the native or codon-optimized ORF2p sequence induced with doxycycline for 14 h, with cells lacking a reporter shown as a control. **(D)** Left: representative flow cytometry dot plots of iRFP versus GFP fluorescence in HEK293T cells expressing the ORF2p reporter with native nucleotide sequence induced with doxycycline and left untreated or treated simultaneously with 10 µM MG-132, or 1 µM TAK-243; the ORF1p reporter is shown untreated as a reference. Right: histograms of iRFP/GFP ratio for the indicated conditions. **(E)** Top: schematic of the cycloheximide chase experiment. ORF2p expression in HEK293T was induced with doxycycline for 16 h, after which translation was blocked with 100 µg/ml cycloheximide in the presence or absence of 2 µM TAK-243, and ORF2p levels were followed by western blot at 0, 1, 2 and 5 h using anti-HA antibody. Bottom: western blot of ORF2p at the indicated times, with actin as loading control. **(F)** Top: schematic of the genome-wide CRISPR screen. K562 cells expressing Cas9 and the ORF2p dual-fluorescence reporter were transduced with a pooled sgRNA library, and cells with elevated iRFP/GFP ratio were isolated by FACS and sequenced. Bottom: gene-level enrichment in the iRFP/GFP-high population relative to the unsorted population, shown as −log₁₀(MAGeCK RRA score), with genes ordered alphabetically.

### A dual-fluorescence reporter to monitor ORF2 mRNA and ORF2p abundance

To interrogate ORF2p regulation, we generated a dual-fluorescence reporter GFP-P2A-iRFP-ORF2p in which GFP and iRFP-ORF2p, encoded by the native L1 sequence, are co-translated from a single transcript through ribosomal skipping at the P2A viral sequence. GFP reports on transcription and mRNA stability and iRFP on ORF2p abundance (**Fig. 1B**). HEK293T cells transfected with the GFP-P2A-iRFP-ORF2p reporter showed robust GFP expression, but substantially lower iRFP fluorescence resulting in an average iRFP/GFP ratio below 1 (**Fig. 1B**). As a control, the GFP-P2A-iRFP-ORF1p showed a ratio close to 1, consistent with efficient translation and stability of the ORF1p fusion protein. To verify the effect was not specific to the reporter design, we employed a GFP-IRES-iRFP-ORF2p construct **(Fig. S1A)**, which, unlike a construct lacking ORF2p, also showed reduced iRFP relative to GFP **(Fig. S1B)**. To rule out that low ORF2p expression is due to toxicity and negative selection, we introduced well-characterized mutations that disrupt the EN and RT domains (*37*) (D205A and D702A, respectively) **(Fig. S1C).** These mutants showed similarly reduced iRFP/GFP ratio in both transient transfections **(Fig. S1D)** and stable lines **(Fig. S1E)**, indicating that low ORF2p levels do not reflect cell death or selective loss of high-expressing cells. Together, these results indicate a post-transcriptional barrier to ORF2p expression.

The reduced iRFP/GFP ratio may result from inefficient translation of ORF2p, potentially due to rare codons in the native ORF2p sequence, or rapid turnover of the iRFP-ORF2p fusion (**Fig. 1C**). To evaluate the contribution of these mechanisms, we used a codon-optimized ORF2p, reasoning that if a low iRFP/GFP ratio is due to degradation rather than inefficient translation, codon optimization should have little effect. Consistent with codon-optimized ORF2p increasing RNA abundance (*38*), GFP and iRFP levels increased 4-fold and 5.5-fold, respectively (**Fig. 1C**). However, the iRFP/GFP ratio increased only 1.6-fold, suggesting that rapid degradation remains a key barrier to ORF2p accumulation. Supporting this, the iRFP/GFP ratio increased upon inhibition of the proteasome with MG-132 or the E1 ubiquitin-activating enzyme with TAK-243, whether using native (2.5-fold and 3.4-fold, respectively; **Fig. 1D**) or codon-optimized ORF2 constructs **(Fig. S1F)**, indicating ubiquitin-dependent proteasomal degradation. To directly assess ORF2p turnover, iRFP-ORF2p tagged with HA was monitored following translation inhibition. ORF2p declined rapidly, an effect completely blocked by E1 inhibition (**Fig. 1E**).

### Genome-wide CRISPR screen identifies PJA2 and USP9X as ORF2p regulators

To identify cellular pathways regulating ORF2p abundance, we performed genome-wide CRISPR/Cas9 screens. HEK293T cells expressing a dual-fluorescence ORF2 reporter and Cas9 were transduced with a pooled sgRNA library (*39*). Cells in the top 1% of GFP or iRFP/GFP ratio were isolated by FACS, enriching for gene knockouts that increase ORF2 mRNA abundance or ORF2p protein relative to transcript, respectively. An initial screen using native ORF2p sequence recovered known L1 regulators but was dominated by factors acting at the transcriptional level and suffered from incomplete separation of mRNA- and protein-abundance effects **(Supplementary text, Fig. S2A-C)**.

To better isolate post-transcriptional effects, we repeated the screen in K562 cells using a codon-optimized reporter **(Fig. S2D)**. As codon optimization increases ORF2 transcript abundance (*38*), this design reduces the influence of transcriptional regulators while permitting greater ORF2 protein accumulation, thereby facilitating identification of factors acting on the protein itself. This screen identified the E3 ubiquitin ligase PJA2 and the deubiquitinase USP9X as top hits (**Fig. 1F, Fig. S2E).** Both genes are broadly expressed across tissues (*40*, *41*), with *PJA2* conserved across vertebrates and *USP9X* from *Drosophila* to human (*42*). PJA2 is implicated in modulating multiple signaling pathways through both degradative and non-degradative ubiquitination, most notably in the negative regulation of interferon signaling (*43*), whereas USP9X is pleiotropic, influencing a broad range of cellular processes (*44–48*).

### PJA2 restricts ORF2p through ubiquitin-mediated proteasomal degradation

Individual CRISPR/Cas9-mediated disruption of PJA2 and USP9X in K562 and HEK293T validated their role in restricting ORF2p levels. Loss of PJA2 (but not its paralog PJA1) and USP9X increased iRFP from the codon-optimized GFP-P2A-iRFP-ORF2 reporter without a major effect on GFP (**Fig. 2A, Fig. S3A,B)**. Untagged ORF2p also accumulated upon PJA2 KO (**Fig. 2B**). The control reporter encoding ORF1 remained unaffected **(Fig. S3C)**. Similarly, PJA2 or USP9X KO increased iRFP from the GFP-IRES-iRFP-ORF2p reporter, but not from the GFP-IRES-iRFP control **(Fig. S3D,E)**, indicating that regulation is independent of the translation initiation mechanism and selective for ORF2p. PJA2 and USP9X KO also increased iRFP from the GFP-P2A-iRFP reporter carrying the native ORF2p nucleotide sequence **(Fig. S3F)** and in HUSH-deficient cells **(Fig. S3G)**. Together, PJA2 and USP9X restrict ORF2p across cell lines, reporter designs, and sequence contexts, independently of known silencing mechanisms.

**Figure 2:**
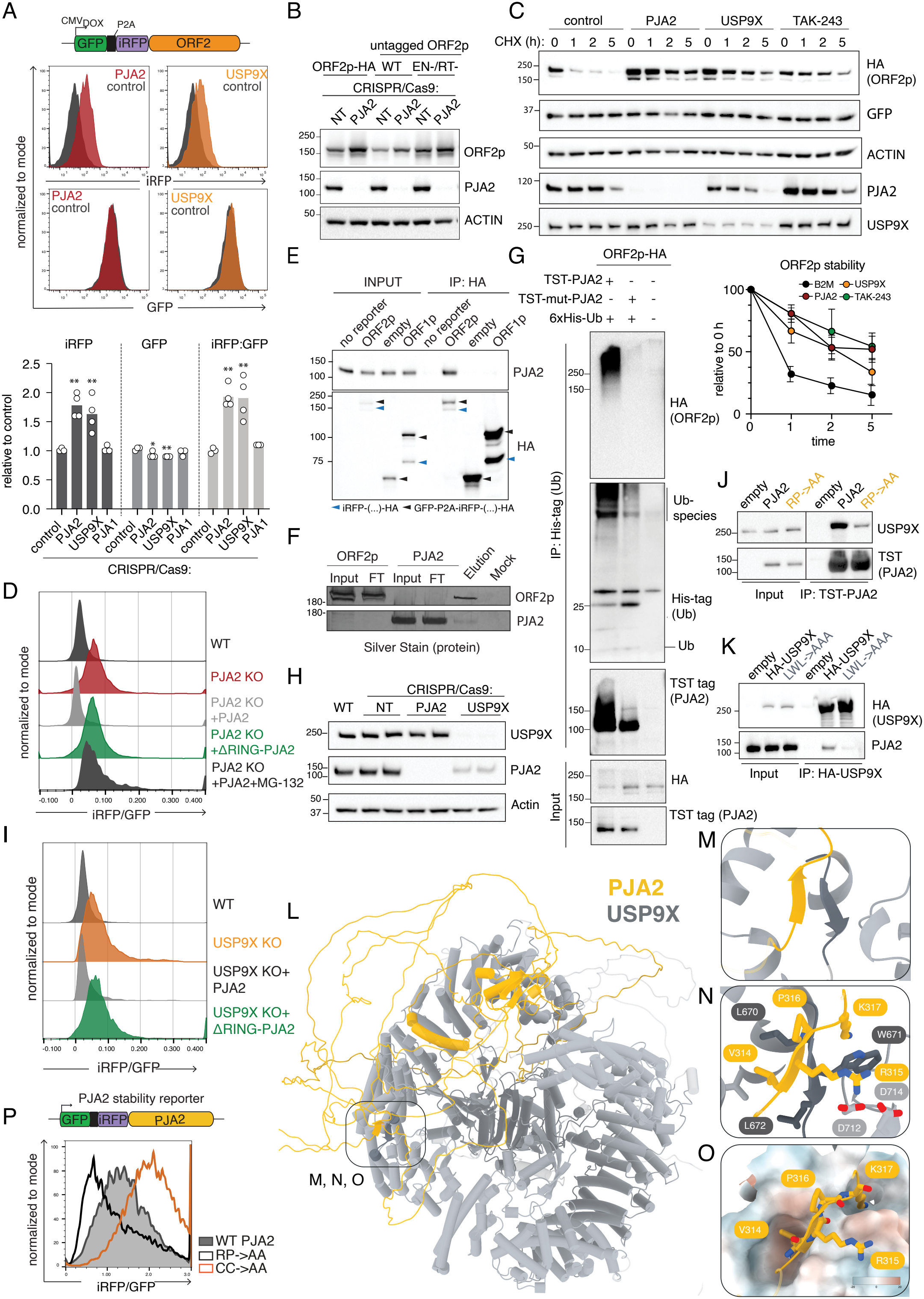
PJA2 limits ORF2p accumulation through proteasome-mediated degradation and is stabilized by USP9X. **(A)** Top: Flow cytometry histograms of GFP and iRFP fluorescence in K562 cells expressing Cas9, the GFP-P2A-iRFP-ORF2p reporter, and sgRNAs targeting B2M (control), PJA2, or USP9X, induced with doxycycline for 16 h. Bottom: quantification of GFP, iRFP, and iRFP/GFP geometric mean fluorescence intensity (gMFI) relative to control sgRNA, for sgRNAs targeting B2M (control), PJA2, PJA1, or USP9X. Data are mean from n = 3-4 biological replicates. One-way ANOVA with Dunnett’s multiple comparisons test against control sgRNA adjusted p-values; iRFP, 0.0015 (PJA2), 0.0068 (USP9X); GFP, 0.0130 (PJA2), 0.0035 (USP9X); iRFP/GFP, 0.0008 (PJA2), 0.0010 (USP9X). **(B)** Western blot of HEK293T CRISPR/Cas9 populations (non-targeting or PJA2 KO) stably expressing HA-tagged or untagged ORF2p (wild-type or EN-/RT-; D205A and D702A), induced with doxycycline for 16 h. **(C)** Left: cycloheximide chase assessing ORF2p stability in K562 cells stably expressing GFP-P2A-iRFP-ORF2p, following CRISPR/Cas9 targeting of B2M (control), PJA2 or USP9X, with TAK-243 treatment shown for comparison. Blots were probed for HA (ORF2p), GFP, PJA2, USP9X and actin. Right: quantification of ORF2p levels normalized to actin and to initial ORF2p levels, mean ± SD from n = 3 biological replicates. One-phase exponential decay fits were calculated; fitted half-lives were 0.42 h (control), 0.99 h (PJA2), 1.13 h (USP9X) and 1.29 h (TAK-243). Decay rates differed significantly between conditions (extra sum-of-squares F test, F(3,40) = 4.719, P = 0.0065). **(D)** Genetic complementation of PJA2 KO. Flow cytometry of iRFP/GFP ratio in non-targeting or PJA2 KO HEK293T cells expressing the GFP-P2A-iRFP-ORF2p reporter, reconstituted with wild-type PJA2 (± 10 µM MG-132) or ΔRING PJA2. **(E)** Anti-HA immunoprecipitation from HEK293T cells without a reporter, or expressing the GFP-P2A-iRFP reporter with HA-tagged ORF1p, ORF2p, or no insert, induced with doxycycline for 16 h and treated with MG-132 for 4 h prior to lysis. Inputs and immunoprecipitates were probed for endogenous PJA2 and HA. **(F)** Silver-stained SDS-PAGE gel of ORF2p-pulldown assay. Purified PJA2 was incubated with ORF2p pre-bound to beads, or with mock-loaded beads. **(G)** HEK293T cells expressing the GFP-P2A-iRFP-ORF2p-HA reporter were co-transfected with His-ubiquitin and wild-type or C634A/C671A PJA2, and induced with doxycycline for 24 h. His-ubiquitin conjugates were purified on Ni-NTA under denaturing conditions (7 M urea, 2 M thiourea, 4% CHAPS, 30 mM Tris) and probed for HA (ORF2p). **(H)** Western blot of PJA2 and USP9X in HEK293T CRISPR/Cas9 populations (non-targeting, PJA2 KO or USP9X KO), with actin as a loading control. **(I)** Genetic complementation of USP9X KO with PJA2. Flow cytometry histograms of the iRFP/GFP ratio in HEK293T non-targeting or USP9X CRISPR/Cas9 population expressing the GFP-P2A-iRFP-ORF2p reporter, induced with doxycycline for 16 h. USP9X KO cells were reconstituted with wild-type or ΔRING PJA2. **(J)** Strep-Tactin pulldown from PJA2 KO HEK293T cells expressing Twin-Strep-tagged wild-type or interface-mutant (VRP→VAA) PJA2 or no construct probed for endogenous USP9X. **(K)** Anti-HA immunoprecipitation from HEK293T cells expressing HA-tagged wild-type or interface-mutant (LWL→AAA) USP9X, or no construct probed for endogenous PJA2. **(L)** Overview of the AlphaFold2-predicted complex, with USP9X shown in grey and PJA2 in gold. Low-confidence regions are displayed with increased transparency. The outlined region contains the predicted b-sheet complementation interface and is enlarged in **(M)**. **(N)** Close-up of the predicted interface highlighting the putative hydrogen bonding between PJA2 R315 and USP9X D712/D714. **(O)** Surface representation of the interface, with USP9X colored by calculated molecular lipophilicity potential, ranging from hydrophilic (teal) to hydrophobic (terracotta). PJA2 is shown as a gold cartoon with selected residues displayed as sticks, illustrating the predicted shape and hydrophobic/polar complementarity of the binding surface. **(P)** Flow cytometry histograms of the iRFP/GFP ratio in HEK293T cells expressing the GFP-P2A-iRFP-PJA2 reporter with wild-type, interface-mutant (VRP→VAA) or catalytically inactive (C634A/C671A) PJA2, induced with doxycycline for 14 h.

We next asked whether PJA2 regulates ORF2p stability. Loss of PJA2 increased ORF2p half-life in K562 and HEK293T, comparable to global ubiquitination inhibition by the E1 inhibitor TAK-243 (**Fig. 2C, Fig. S4A)**. Re-expression of wild-type, but not catalytically inactive ΔRING-PJA2, restored the iRFP/GFP ratio to wild-type levels, but this was abolished by proteasome inhibition with MG-132 (**Fig. 2D**), indicating that PJA2, through its E3 ligase activity, targets ORF2p for proteasomal degradation. Consistent with direct targeting, ORF2p co-immunoprecipitated with both overexpressed ΔRING-PJA2 and endogenous PJA2 (**Fig. 2E, Fig. S4B).** The binding was specific, as ORF1p and fluorescent proteins (GFP/iRFP) did not immunoprecipitate endogenous PJA2 (**Fig. 2E),** and it was insensitive to RNase, indicating that RNA neither mediates nor occludes the interaction **(Fig. S4C).** Purified ORF2p and PJA2 also form a complex in vitro (**Fig. 2F, Fig. S4D)**, demonstrating that no additional cellular factors are required. This was unaffected by pre-assembly of ORF2p with a 30-nucleotide poly(A) RNA **(Fig. S4E),** indicating that PJA2 can bind RNA-associated ORF2p.

To assess whether PJA2 ubiquitinates ORF2p, we performed His-ubiquitin pulldown in HEK293T co-expressing ORF2p and wild-type or catalytically inactive PJA2 (C634A, C671A). ORF2p ubiquitination was detected with wild-type but not catalytically inactive PJA2 (**Fig. 2G**), demonstrating that PJA2 ubiquitinates ORF2p in cells.

### USP9X restricts ORF2p by stabilizing PJA2

Loss of USP9X increased ORF2p half-life in K562 and HEK293T (**Fig. 2C, Fig. S4A).** Notably, PJA2 was markedly reduced upon USP9X KO, suggesting that ORF2p accumulates in USP9X KO due to the loss of PJA2 (**Fig. 2H, Fig. S5A)**. Re-expression of wild-type, but not ΔRING PJA2, rescued the USP9X KO phenotype (**Fig. 2I**), and combined loss of PJA2 and USP9X had no additional effect on ORF2p accumulation **(Fig. S5B)**, consistent with USP9X acting through PJA2. Furthermore, USP9X KO reduced the iRFP/GFP ratio of GFP-P2A-iRFP-PJA2 reporter **(Fig. S5C)**, indicating that USP9X promotes PJA2 stability.

USP9X and PJA2 co-immunoprecipitated (**Fig. 2J,K**), confirming a physical interaction. To define the molecular basis, we modeled the complex using AlphaFold2 (**Fig. 2L, Fig. S5D).** The model predicted a β-sheet complementation interface, whereby short, conserved β-strands from each protein **(Fig. S5E)** form an antiparallel β-sheet stabilized by backbone hydrogen bonds (**Fig. 2M**). Interface specificity is conferred by a salt bridge between PJA2 R315 and USP9X D712/D714, while hydrophobic packing of PJA2 V314 against a USP9X leucine-rich groove (L612, L670, L672) stabilizes the interaction (**Fig. 2N,O**). Validating this model, substitution within the PJA2 β-strand (VRP→VAA) reduced USP9X binding, and mutation of the USP9X β-strand (LWL→AAA) disrupted PJA2 binding (**Fig. 2J,K**). USP9X-binding deficient PJA2 VRP→VAA mutant reduced, while catalytically inactive C634A/C671A increased the iRFP/GFP ratio of the GFP-P2A-iRFP-PJA2 reporter (**Fig. 2P, Fig. S6A)**. Thus, PJA2 stability is promoted by USP9X association and restricted by its own catalytic activity. Re-expression of wild-type USP9X, but not deubiquitinase-deficient C1566A or PJA2-interface mutant LWL→AAA, restored endogenous PJA2 levels in USP9X KO cells **(Fig. S6B, C)**, demonstrating that both USP9X catalytic activity and its PJA2 interaction are required for PJA2 stabilization. Finally, re-expression of wild-type USP9X also rescued the elevated iRFP/GFP ratio of ORF2p reporter in USP9X KO cells, while PJA2-binding mutant LWL→AAA and catalytically inactive C1566A USP9X showed only partial or no rescue **(Fig. S6D,E)**. Together, these results suggest that USP9X deubiquitinates PJA2 to promote PJA2 stability and ORF2p degradation. The USP9X-dependent stabilization is, however, not strictly specific to PJA2, as proteomic analysis of USP9X KO cells revealed the depletion of additional E3 ligases **(Fig. S6F)**, a finding consistent with reported roles of USP9X in stabilizing other E3 ligases (*44*, *49–51*).

### The conserved region of 490-600aa of PJA2 recognizes the C-terminal domain of ORF2p

We next sought to map the interaction domains of PJA2 and ORF2p. Conservation analysis using ConSurf (*52*) revealed conserved regions outside the RING domain **(Fig. S5E)**, prompting truncation mutagenesis (**Fig. 3A**). As ΔRING-PJA2, lacking 633-708aa, retains ORF2p binding, truncations were made in this background. Deletion of 490-708aa completely abolished ORF2p binding, while 540-600aa partially reduced it; deletion of 1-99aa had no effect (**Fig. 3A**). Consistent with this, PJA2 lacking 490-600aa, despite retaining its catalytic activity, failed to rescue the elevated iRFP/GFP ratio in PJA2 KO and USP9X KO, whereas wild-type and the 1-99aa deletion rescued and the 540-600aa deletion rescued partially (**Fig. 3B, Fig. S7A,B)**.

**Figure 3:**
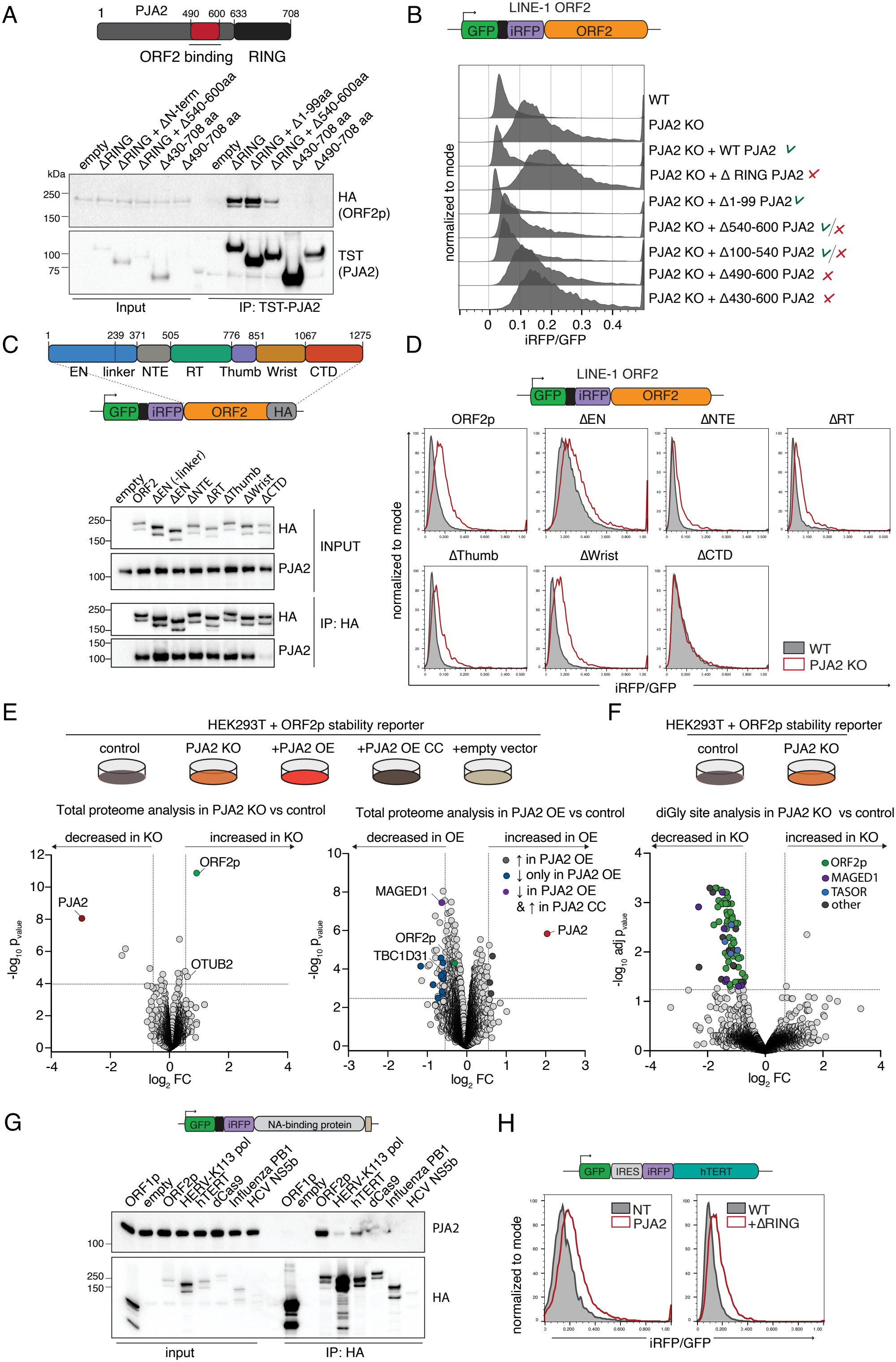
Substrate recognition and specificity of PJA2. **(A)** Strep-Tactin pulldown of Twin-Strep-tagged ΔRING PJA2, or the indicated deletion mutants, from HEK293T cells co-expressing HA-tagged ORF2p from the GFP-P2A-iRFP reporter. Eluates were probed for HA (ORF2p) and PJA2; untransfected cells served as a control. **(B)** Flow cytometry histograms of the iRFP/GFP ratio in HEK293T CRISPR/Cas9 non-targeting or PJA2 KO populations expressing the GFP-P2A-iRFP-ORF2p reporter, induced with doxycycline for 16 h, with PJA2 KO cells reconstituted with wild-type PJA2 or the indicated deletion mutants. **(C)** Anti-HA immunoprecipitation from HEK293T cells without a reporter, or expressing HA-tagged wild-type ORF2p or the indicated domain deletion mutants from the GFP-P2A-iRFP reporter, induced with doxycycline for 14 h. **(D)** Flow cytometry histograms of the iRFP/GFP ratio in parental or PJA2 KO HEK293T cells expressing the GFP-P2A-iRFP-ORF2p reporter with wild-type ORF2p or the indicated domain deletion mutants, induced with doxycycline for 16 h. **(E)** Volcano plots of total proteome changes in PJA2 KO or PJA2 overexpression relative to control (non-targeting) HEK293T cells stably expressing the GFP-P2A-iRFP-ORF2p reporter. Proteins that also changed in the empty vector versus control comparison, or in the same direction upon C634A/C671A PJA2, were excluded. The y-axis shows the raw p-value (−log₁₀). Dashed lines indicate significance thresholds (adjusted p<0.05 and |log_2_fold change|>0.58). n = 3 independent populations or transfections. **(F)** Volcano plots of K-ε-GG site changes in PJA2 KO relative to non-targeting HEK293T cells stably expressing the GFP-P2A-iRFP-ORF2p reporter. The y-axis shows the adjusted p-value (−log₁₀). Dashed lines indicate significance thresholds (adjusted p < 0.05, |log_2_fold change|>0.58). n = 3 independent populations. **(G)** Anti-HA immunoprecipitation from HEK293T cells expressing the GFP-P2A-iRFP reporter with the indicated HA-tagged proteins, probed for endogenous PJA2. **(H)** Flow cytometry histograms of the iRFP/GFP ratio in HEK293T cells expressing the GFP-IRES-iRFP-TERT reporter, in non-targeting or PJA2 KO CRISPR/Cas9 populations (left), and in untransfected cells or cells expressing ΔRING PJA2 (right).

To identify the region of ORF2p recognized by PJA2, we generated deletions of each annotated ORF2p domain (endonuclease, N-terminal extension, reverse transcriptase, Thumb, Wrist, and C-terminal domain [CTD]) and assessed PJA2 binding by co-immunoprecipitation and sensitivity to PJA2 KO and dominant-negative ΔRING-PJA2, which retains substrate binding but cannot ubiquitinate. Only deletion of the CTD abolished PJA2 binding and rendered ORF2p insensitive to both PJA2 KO and dominant-negative PJA2 (**Fig. 3C,D, Fig. S7C,D)**, identifying the CTD as the PJA2-binding domain. The CTD is positively charged **(Fig. S7E)** and binds DNA during retrotransposition (*21*, *53*). Notably, the PJA2 490-600aa region is enriched in negatively charged residues **(Fig. S7E)**, suggesting that electrostatic interactions may contribute to PJA2-ORF2p recognition.

### PJA2 has a limited impact on the proteome and ubiquitinome

Charge-based interaction between PJA2 and ORF2p suggested potential promiscuity in PJA2 targeting. To understand whether PJA2 is selective for ORF2p, we performed total proteome analysis in HEK293T stably expressing the GFP-P2A-iRFP-ORF2p reporter in wild type (non-targeting CRISPR/Cas9), PJA2 KO (PJA2-targeting CRISPR/Cas9), and PJA2 overexpression conditions (wild-type, catalytically inactive C634A/C671A PJA2, or empty vector) (**Fig. 3E, schematic).** PJA2 KO resulted in upregulation of ORF2p, with OTUB2 as the only other significant change (**Fig. 3E**), indicating that PJA2 loss has a limited impact on global protein abundance. PJA2 overexpression, but not empty vector or catalytically inactive C634A/C671A PJA2, reduced the abundance of a limited set of proteins, including the known PJA2 substrate TBC1D31 (*54*) and MAGED1 (**Fig. 3E**). Notably, MAGED1 accumulated upon overexpression of catalytically inactive PJA2 (**Fig. 3E**), consistent with a dominant-negative effect, nominating MAGED1 as a candidate PJA2 substrate.

To directly identify potential ubiquitination targets, we performed diGly proteomics, which enriches for the ubiquitin remnant retained on lysine residues following trypsin digestion (K-ε-GG). PJA2 loss resulted in decreased ubiquitination at 76 K-ε-GG sites across 15 proteins, with ORF2p accounting for the majority (50 sites) (**Fig. 3F**). Differentially ubiquitinated sites were distributed across all ORF2p domains but depleted from the CTD **(Fig. S7F)**, consistent with ubiquitination occurring outside the PJA2-binding interface. Among the remaining hits, MAGED1 and TASOR showed the highest number of differential K-ε-GG sites (7 and 4, respectively), further supporting MAGED1 as a candidate PJA2 substrate (**Fig. 3F**). Unlike MAGED1, TASOR showed no detectable change in protein abundance (**Fig. 3E**), suggesting a non-degradative or indirect effect. Together, these results indicate that PJA2 does not broadly remodel the proteome or ubiquitinome, supporting the specificity of ORF2p targeting.

### PJA2 function may extend to telomerase reverse transcriptase TERT

Although PJA2 exhibited specificity in proteomic analyses, ORF2p is an unusual protein in the human proteome, as reverse transcriptase activity is otherwise rare among cellular proteins. We therefore asked whether PJA2 also interacts with related proteins. We tested a panel of reverse transcriptases and other nucleic acid-processing enzymes expressed from GFP-P2A-iRFP reporter, including TERT, human endogenous retrovirus K113 Pol (HERV-K113 Pol), hepatitis C virus NS5B (HCV NS5B), influenza PB1 and dCas9, with ORF1p and a no-insert reporter as controls. Of these, TERT co-immunoprecipitated endogenous PJA2 (**Fig. 3G**) and TERT was also ubiquitinated by PJA2 in cells **(Fig. S8A).** Despite lacking detectable binding, HERV-K113 Pol, NS5B, PB1, and dCas9 decreased upon overexpression of wild-type PJA2 **(Fig. S8B,C)**, most likely reflecting promiscuous activity of supraphysiological PJA2 rather than specific substrate recognition. In a more stringent test, dominant-negative ΔRING-PJA2, which should stabilize only proteins that engage endogenous PJA2, significantly increased only ORF2p and TERT **(Fig. S8C).** Importantly, TERT also accumulated modestly upon loss of PJA2 (**Fig. 3H**). Together, these findings are consistent with PJA2 preferentially targeting ORF2p and identify TERT as a potential additional substrate.

### ORF1p protects ORF2p from PJA2

We have shown that PJA2 regulates ORF2p abundance. Yet cellular ORF2p is predominantly expressed from the bicistronic L1 mRNA, where ORF1p and ORF2p assemble with their encoding RNA to form the L1 RNP. We therefore asked whether assembly of ORF2p into the L1 RNP influences its association with PJA2. ORF1p co-immunoprecipitated with ORF2p expressed from the bicistronic L1 construct, consistent with formation of an L1 RNP, and in this context PJA2 association with ORF2p was largely abolished despite robust recovery of ORF2p (**Fig. 4A**). Consistent with loss of binding, monocistronic but not bicistronic ORF2p accumulated upon PJA2 KO or expression of dominant-negative ΔRING-PJA2 across multiple experimental contexts (**Fig. 4B, Fig. S9A-F).** This was not explained by differences in expression, as ORF2p abundance was comparable in ORF2p-positive cells, even though the bicistronic construct produced ORF2p in only a fraction of cells.

**Figure 4:**
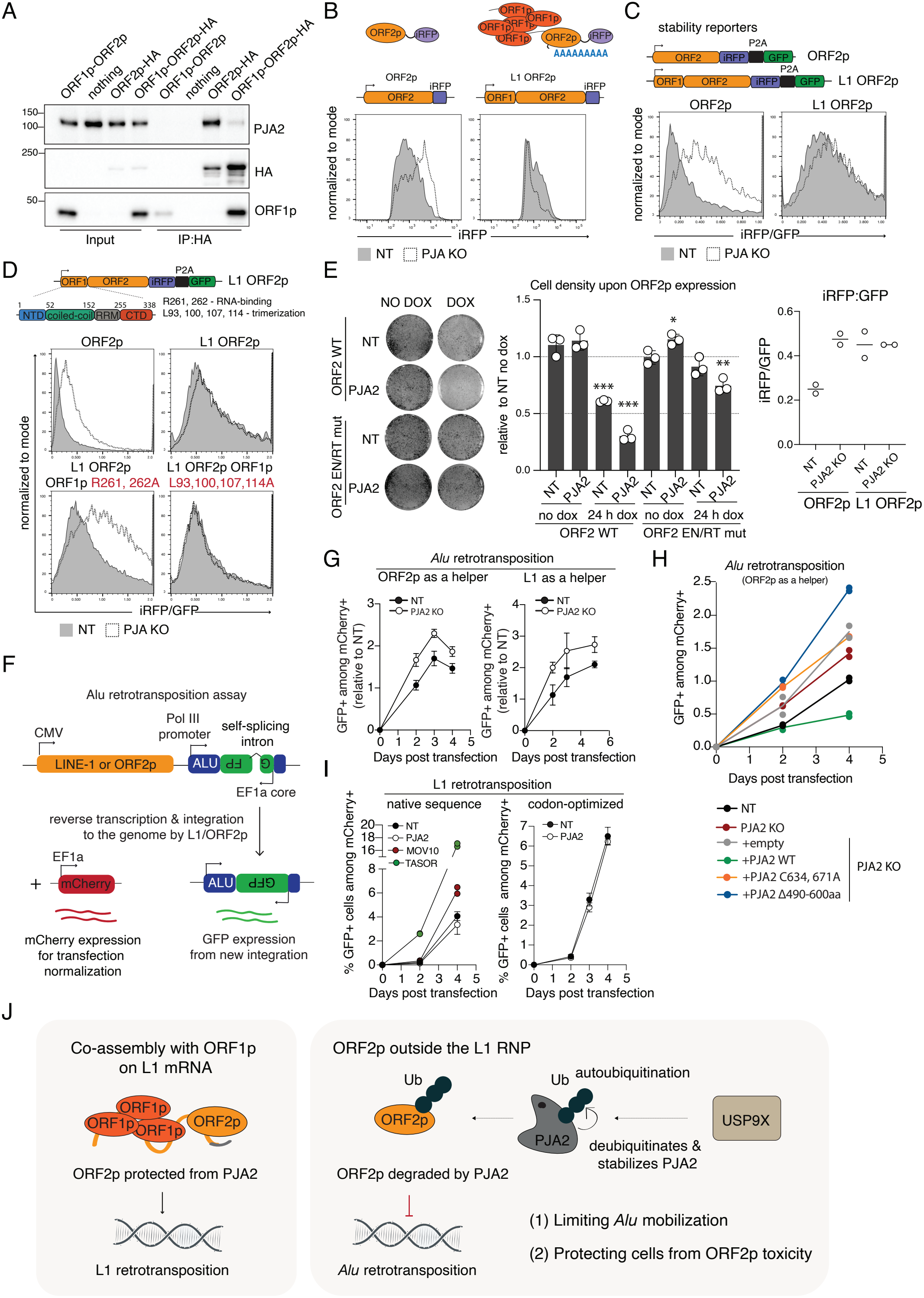
Selective degradation protects against ORF2p-toxicity and restricts *Alu* mobilization. **(A)** Anti-HA immunoprecipitation from HEK293T cells without a reporter or transiently transfected with HA-tagged ORF2p expressed for 48 h from a bicistronic L1 (ORF1p-ORF2p, 1x) or monocistronic construct (0.1x of the bicistronic plasmid), or with an untagged bicistronic L1 to control for non-specific ORF1p binding. The monocistronic plasmid was used at a lower dose to match bicistronic ORF2p expression. Cells were treated with 20 µM MG-132 for 3 h before lysis. **(B)** Flow cytometry histograms of iRFP fluorescence in HEK293T non-targeting or PJA2 KO populations expressing iRFP-tagged ORF2p from a monocistronic construct or from a bicistronic L1 (ORF1p-ORF2p), induced with doxycycline for 14 h. **(C)** Top: schematic of the monocistronic and bicistronic ORF2p stability reporters. Bottom: flow cytometry histograms of the iRFP/GFP ratio in HEK293T non-targeting or PJA2 KO populations expressing the indicated reporter, induced with doxycycline for 14 h (left) with quantification (right). Data are mean from n = 2 biological replicates. **(D)** Top: schematic of the bicistronic ORF2p stability reporter showing the ORF1p domains. Bottom: flow cytometry histograms of the iRFP/GFP ratio in HEK293T non-targeting or PJA2 KO populations expressing monocistronic ORF2p, wild-type bicistronic L1 (ORF1p-ORF2p), or bicistronic L1 carrying the indicated ORF1p mutations, induced with doxycycline for 14 h. **(E)** Clonogenic survival of HEK293T non-targeting or PJA2 KO populations following 24 h induction of stably integrated wild-type or EN/RT mutant ORF2p and 7 days of recovery. Left: representative crystal violet staining. Right: quantification relative to uninduced non-targeting cells. Data are mean ± SD from n = 3 biological replicates. One-way ANOVA with Dunnett’s multiple comparisons test against ORF2p WT NT no dox, adjusted p value: <0.0001 NT dox, <0.0001 PJA2 dox or against ORF2p EN/RT mut NT no dox: 0.0383 PJA2 no dox, 0.0032 PJA2 dox. **(F)** Schematic of the *Alu* retrotransposition assay. **(G)** *Alu* retrotransposition in HeLa-CCL2 non-targeting or PJA2 KO populations, with ORF2p (left) or full-length L1 (right) as helper. Cells were transfected with the *Alu* reporter and mCherry plasmids at a 9:1 ratio, and GFP-positive cells were quantified among mCherry-positive cells at the indicated times post-transfection. Data are mean ± SD from n = 3 independent populations. Statistical significance was assessed by two-way repeated-measures ANOVA with Geisser-Greenhouse correction. ORF2p helper: effect of genotype, P = 0.0004; interaction, P = 0.1698; Šidák’s multiple comparisons test, P = 0.0094 (day 2), 0.0154 (day 3) and 0.0451 (day 4). L1 helper: effect of genotype, P = 0.0045; interaction, P = 0.6914. **(H)** *Alu* retrotransposition with ORF2p as helper in HeLa-CCL2 non-targeting or PJA2 KO populations, with PJA2 KO cells reconstituted with wild-type PJA2, catalytically inactive PJA2 (C634A/C671A), PJA2 Δ490–600, or empty vector. GFP-positive cells were measured among mCherry-positive cells at 2 and 4 days after reporter transfection. Points represent individual values from n = 2 technical replicates. See Fig. S11J for independent validation with doxycycline-inducible PJA2 constructs. **(I)** L1 retrotransposition in HeLa-CCL2 non-targeting, PJA2, MOV10 or TASOR CRISPR/Cas9 populations transfected with an L1-GFP reporter of native (left) or codon-optimized (right) sequence, measured as the percentage of GFP-positive cells among mCherry-positive cells at the indicated times after reporter transfection. MOV10 and TASOR depletion serve as positive controls for the native reporter. Data are mean ± SD from n = 3 (NT, PJA2) or individual values from n=2 (TASOR, MOV10) independent populations. **(J)** Model for selective ORF2p degradation. PJA2 ubiquitinates ORF2p outside the L1 RNP and targets it for proteasomal degradation. ORF2p within the RNP is protected by ORF1p. This selectivity limits ORF2p toxicity and restricts *Alu* retrotransposition, which depends on ORF2p acting in trans, while L1 retrotransposition is unaffected. PJA2 itself is stabilized by USP9X.

To assess ORF2p stability independently of transcription and translation, we used a dual-fluorescence reporter ORF2p-iRFP-P2A-GFP (**Fig. 4C**). Because GFP is produced only after ORF2p has been translated, GFP reports on ORF2p synthesis, iRFP on ORF2p accumulation and the iRFP/GFP ratio provides a measure of stability. Bicistronic ORF2p showed a higher basal iRFP/GFP ratio than monocistronic ORF2p, suggesting that it is more stable (**Fig. 4C**). Upon PJA2 KO or ΔRING-PJA2 expression, the iRFP/GFP ratio increased selectively for monocistronic ORF2p, reaching that of the bicistronic reporter, which was largely unaffected (**Fig. 4C, Fig. S9G).** These results suggest that PJA2 selectively targets ORF2p in the absence of ORF1p, and that ORF2p within the L1 RNP is protected from PJA2.

If ORF2p is shielded from PJA2 by assembly into the L1 RNP, disrupting RNP formation should generate free ORF2p even in the bicistronic context, rendering it PJA2-sensitive. The L1 RNP formation is RNA-dependent, with both proteins co-assembling with L1 RNA (*55*, *56*). We therefore analyzed L1 carrying the ORF1p mutant R261,262A **(Fig. S10A)**, which alters two conserved arginines in the ORF1p CTD, strongly reducing RNA binding and, consequently, impairing L1 RNP assembly and L1 retrotransposition **(Fig. S10B)** (*7*, *10*). ORF2p expressed from the R261,262A L1 accumulated upon PJA2 KO or ΔRING-PJA2 expression (**Fig. 4D, Fig. S10C-E).** In contrast, ORF2p from wild-type L1 remained insensitive, as did ORF2p from an ORF1p coiled-coil mutant in which the core heptad leucines were substituted with alanine (L93A/L100A/L107A/L114A). This mutant abolishes retrotransposition **(Fig. S10B)** but leaves the RNA-binding RRM and CTD intact. This suggests that ORF2p protection requires ORF1p-ORF2p co-assembly on L1 RNA and is not conferred by ORF1p expression or retrotransposition competence alone. All effects were preserved when analysis was restricted to cells matched for GFP expression **(Fig. S10F, G).** Collectively, these data indicate that L1 particle assembly, rather than the expression context, determines whether ORF2p is targeted by PJA2.

### PJA2 loss sensitizes cells to ORF2p-induced toxicity

ORF2p is known to be toxic. Its endonuclease activity causes DNA double-strand breaks (*18*, *20*) and its reverse transcriptase activity can generate cytosolic RNA:DNA hybrids that activate innate immune signaling through cGAS/STING (*21*). Subcellular fractionation showed that PJA2 and USP9X are predominantly cytosolic, as is free ORF2p expressed from a monocistronic construct **(Fig. S11A)**, suggesting that PJA2-mediated regulation occurs primarily in the cytosol. To test whether PJA2 protects cells from ORF2p-mediated toxicity, we induced ORF2p expression from a stably integrated monocistronic construct for 24 hours in non-targeting or PJA2 KO cells. Wild-type ORF2p induction reduced cell viability by ∼35% in non-targeting cells and ∼60% in PJA2 KO cells relative to uninduced controls, as measured by CellTiter-Glo **(Fig. S11B).** Catalytically inactive EN-/RT- mutant ORF2p caused only ∼20% viability loss regardless of genotype, suggesting that toxicity is largely dependent on enzymatic activity. A clonogenic assay corroborated these results: after 24 hours of ORF2p induction and 7 days of recovery, 60% of non-targeting cells survived relative to uninduced controls, compared with only 30% of PJA2 KO cells (**Fig. 4E**). EN-/RT- mutant ORF2p caused a modest reduction in survival that was largely independent of PJA2.

To confirm that PJA2 loss sensitizes cells to ORF2p-induced toxicity in a competitive setting, we co-cultured BFP-marked non-targeting and PJA2 KO cells and monitored their relative abundance by flow cytometry following ORF2p expression. The proportion of PJA2 KO cells remained relatively stable in the absence of ORF2p but declined progressively upon its expression, from an initial 47% to 38.3% by day 5 with wild-type ORF2p and to 40.3% with EN-/RT- mutant **(Fig. S11C).** Together, these results indicate that PJA2 protects cells from the toxic consequences of cytosolic ORF2p expression.

### PJA2 selectively restricts *Alu* retrotransposition

Selective targeting of ORF2p outside the L1 RNP suggests that PJA2 may restrict elements that can be mobilized by ORF2p in *trans.* Unlike L1, non-autonomous *Alu* elements do not strictly require ORF1p (*15*, *57*, *58*). Thus, we asked whether PJA2 restricts *Alu* retrotransposition. HeLa-CCL2 cells were co-transfected with a single plasmid encoding both an ORF2p or L1 helper and an *Alu* element tagged with an intron-disrupted GFP cassette expressed only following retrotransposition (*59*), together with an mCherry plasmid to control for transfection efficiency (**Fig. 4F, Fig. S11F).** PJA2 KO increased *Alu* retrotransposition approximately 1.5-fold relative to non-targeting HeLa (**Fig. 4G, Fig. S11D, G)**, an effect also observed with MOV10 depletion, a known *Alu*/L1 restriction factor (*28*) **(Fig. S11E,I)**. Re-expression of wild-type PJA2, but not C634A/C671A PJA2 or Δ490-600 PJA2, rescued the phenotype (**Fig. 4H, Fig. S11J-L).** As *Alu* mobilization requires functional ORF2p, these results indicate that PJA2 restricts a retrotransposition-competent pool of ORF2p rather than clearing misfolded or non-functional protein. Importantly, *Alu* retrotransposition was similarly increased in PJA2 KO when ORF2p was supplied from a bicistronic L1 (**Fig. 4G, Fig. S11H)**, a context that favors L1 RNP assembly and in which overall ORF2p abundance is unaffected by PJA2 loss. This implies that a bicistronic L1 produces a minor PJA2-sensitive pool of ORF2p that supports *Alu* mobilization. Conversely, L1 retrotransposition depends on the RNP-associated pool, which remains insensitive to PJA2 and should therefore be unaffected by PJA2 loss. Indeed, PJA2 depletion did not affect L1 retrotransposition, assessed using an L1-GFP reporter (*60*) in HeLa-CCL2 and K562 cells (**Fig. 4I, Fig. S12A-C).** This held across native and codon-optimized reporter sequences, transient and stably integrated reporters, and both CRISPR knockout and CRISPRi, whereas the same assay detected increased retrotransposition upon TASOR or MOV10 depletion (**Fig. 4I, Fig. S12A).** PJA2 therefore restricts the *trans*-mobilizing activity of ORF2p without affecting L1 retrotransposition in *cis*. Together, these results support a model in which PJA2 selectively targets ORF2p outside the L1 RNP, protecting cells from ORF2p toxicity and restricting *Alu* retrotransposition without affecting L1 mobilization (**Fig. 4J, model).**

## Discussion

ORF2p, the catalytic engine of L1, remains one of the most elusive proteins in human cells. Through an unbiased CRISPR screen, we identify PJA2 as the E3 ubiquitin ligase that selectively targets ORF2p outside L1 RNPs for proteasomal degradation. Consistent with this selectivity, loss of PJA2 increased *Alu* retrotransposition, which does not strictly require L1 RNP assembly (*15*, *57*), whereas L1 retrotransposition, which depends on the RNP (*10*), remained unaffected. This selective regulation is unusual, as other restriction factors, including MOV10 and ZAP, restrict L1 and *Alu* alike (*28*, *29*).

Selective degradation restricts ORF2p enzymatic activity to its physiological context within the L1 RNP. Unlike canonical protein quality control pathways that eliminate damaged or inactive proteins, PJA2 selectively targets a catalytically competent enzyme, sparing it once assembled into the L1 RNP. This resembles orphan-subunit quality control, which removes unassembled subunits of multi-protein complexes (*61–63*), though here degradation appears to mitigate the hazard of an enzyme acting outside its RNP rather than maintain stoichiometry. Indeed, ORF2p expression is toxic (*18*) and we show that cells lacking PJA2 are sensitized to ORF2p-induced death in a manner largely dependent on ORF2p catalytic activities.

How does PJA2 discriminate between RNP-free and RNP-associated ORF2p? The discriminator is not L1 mRNA, as ORF2p itself binds RNA (*64*), and PJA2 binding was unaffected by RNase or pre-assembly with RNA. Instead, protection requires ORF1p, and specifically its engagement with L1 mRNA since disrupting ORF1p RNA binding and RNP assembly rendered ORF2p expressed from the L1 mRNA sensitive to PJA2. Protection may simply be steric: ORF2p and a large molar excess of ORF1p occupy the same L1 mRNA, where ORF1p assembly shields ORF2p from PJA2. Alternatively, ORF2p may be sequestered from cytosolic PJA2 within ORF1p condensates (*65*). Because ORF1p RNA binding is itself required for condensate formation in cells (*65*), our data do not distinguish these possibilities.

Our data also suggest that RNP assembly protects ORF2p from proteasomal surveillance and attribute a function to ORF1p beyond nucleic acid chaperone activity. By occupying the L1 transcript, ORF1p may shield cytosolic ORF2p from PJA2. Because ORF2p is scarce, protecting the fraction that assembles correctly may be essential for L1 to complete retrotransposition. *Alu* RNA, by contrast, forms an RNP with SRP9/14 (*66*, *67*) and does not require ORF1p (*15*, *57*, *58*). ORF2p within the *Alu* RNP may therefore lack this protection and be targeted by PJA2. The *Alu* RNA-SRP9/14 particle is thought to engage ORF2p at the ribosome (*68*, *69*), where PJA2 is not known to act, making it unlikely that PJA2 competes with *Alu* RNA for newly synthesized ORF2p. More likely, PJA2 limits *Alu* mobilization by degrading ORF2p in *Alu* RNPs once they are released from the ribosome.

Quantitative proteomics and diGly profiling did not reveal widespread changes following PJA2 loss. This may reflect the genuine specificity of PJA2. Alternatively, PJA2 may regulate additional substrates, whose degradation, like that of ORF2p, is restricted to a minor fraction of total protein and is not readily detectable by global measurements. The same may hold for TERT, which our data nominate as a potential PJA2 substrate. In our experiments, TERT was expressed without its RNA component TERC and was only modestly sensitive to PJA2, possibly reflecting protection by cytosolic TERT chaperones, akin to ORF1p-mediated protection of ORF2p. The identification of TERT also raises the possibility that PJA2 may contribute to surveillance of cellular reverse transcriptase activity, although how PJA2 recognizes both ORF2p and TERT is unclear: TERT has no domain homologous to the ORF2p CTD, arguing against a shared structural interface. Structural analysis of PJA2 in complex with each substrate will be needed to define the basis of recognition.

ORF2p-derived peptides are presented on MHC class I in cancer, where L1 is reactivated, but not in most normal tissues (*36*). This makes ORF2p an attractive tumor-restricted antigen yet raises the question of how an otherwise undetectable protein is processed for antigen presentation. Peptide presentation depends on the rate of proteasomal degradation (*70*), yet the pathway generating ORF2p peptides was unknown. ORF2p outside the L1 RNP is less stable than L1 RNP-assembled ORF2p and is therefore a plausible source of the peptides. By identifying the E3 ligase responsible for ORF2p turnover, we provide a candidate route for the generation of ORF2p-derived MHC peptides. Notably, PJA2 expression is reduced across multiple human cancers relative to normal tissue (*71*), yet its loss confers no apparent growth advantage in cancer cell lines (*72*), which could reflect selection through immune surveillance rather than cell-autonomous advantage. This raises the possibility that PJA2 downregulation limits presentation of tumor-specific ORF2p peptides and thereby contributes to immune evasion. Determining how RNP-associated ORF2p is degraded, and how degradation of each ORF2p pool contributes to antigen presentation, will be important for understanding the immunogenicity of ORF2p and may ultimately inform efforts to exploit ORF2p-derived MHC peptides as a tumor-restricted target for cancer immunotherapy.

## Supplementary Text

To identify cellular pathways regulating ORF2p abundance, we performed genome-wide CRISPR/Cas9 screens. HEK293T expressing a dual-fluorescence ORF2 reporter and Cas9 were transduced with a pooled sgRNA library (*39*). Cells in the top 1% of GFP or iRFP/GFP ratio were isolated by FACS, enriching for gene knockouts that increase ORF2 mRNA abundance or ORF2p protein relative to transcript, respectively. Among hits in the top 1% of GFP, we recovered multiple known regulators of L1 mRNA abundance, including the HUSH complex (*26*), TUT4 (*30*), SAFB (*73*), and DBR1 (*74*), validating our screen **(Fig. S2A)**. Hits enriched in the top 1% of iRFP/GFP ratio included proteasome subunits, ribosomal proteins, and the ubiquitin-activating enzyme UBA1 **(Fig. S2B)**. We validated these results by generating individual gene knockouts of selected genes in cells carrying native and codon-optimized reporters **(Fig. S2C)**. Disruption of transcriptional regulators (e.g., MPP8 or NELFCD) increased both GFP and iRFP without altering iRFP/GFP ratio, while loss of proteasome subunit PSMC4 increased iRFP/GFP through an increase in iRFP, with a larger effect observed in the codon-optimized context. Notably, several genes enriched in the GFP+ population were also detected in the high-ratio sort, despite showing no change in iRFP/GFP upon individual validation, suggesting that the screen may have incomplete separation of transcriptional and post-transcriptional effects.

## Acknowledgments

We thank Thi Hoang Duong (Kelly) Nguyen for discussions, Paul Lehner for providing plasmids, and members of the Steinmetz lab for discussions. Cell sorting and flow cytometry analysis for this project were done on instruments in the Stanford Shared FACS Facility (RRID:SCR_017788).

## Funding

European Molecular Biology Organization Postdoctoral Fellowship ALTF 746-2022 (MS) Life Science Alliance Bridging Excellence Fellowship (MS)

Erasmus+ Programme of the European Union (MH)

Japan Society for the Promotion of Science KAKENHI grants 26K01990, 26K23183 and 26H01551 (TM)

Dieter Schwarz Foundation Endowed Professorship (LMS)

## Author contributions

M.S. conceived and led the study, designed and performed most of the experiments, analyzed the data and wrote the manuscript. M.H. provided technical assistance under supervision of M.S. M.Sei. processed and analyzed proteomics and diGly samples, with help from J.J.S. M.Sa. provided resources and supervision for the proteomics work. O.R. purified PJA2 and ORF2p and performed the in vitro binding assays, supervised by G.G. S.A. and T.M. provided the *Alu* retrotransposition reporter. S.J. provided critical insight and discussion throughout the project and performed the AlphaFold2 modeling and ConSurf conservation analysis. L.M.S. acquired funding, provided resources and supervised the study. All authors reviewed and edited the manuscript.

## Data, code, and materials availability

All data are available in the main text or supplementary materials. The mass spectrometry proteomics data have been deposited to the ProteomeXchange Consortium via the PRIDE partner repository with the dataset identifier PXD087931 and 10.6019/PXD087931. This paper does not report original code. All unique reagents generated in this study are available from the corresponding author(s) upon reasonable request.

## Materials and Methods

### Plasmids

A list and details of all plasmids used in the study are in **Table S1.** Constructs were generated by standard molecular cloning techniques and HiFi assembly, except sgRNA plasmids, which were generated by Golden Gate assembly. Plasmids were verified by whole-plasmid sequencing or by Sanger sequencing for sgRNA plasmids. Previously published plasmids were obtained from Addgene or kindly provided by Paul Lehner (University of Cambridge). *Alu* retrotransposition reporters were derived from the plasmids described in (*59*).

### Cell culture

HEK293T, K562 and HeLa-CCL2 cells were obtained from ATCC and authenticated by the vendor. HEK293T and HeLa-CCL2 cells were cultured in high-glucose DMEM with GlutaMAX supplemented with 10% fetal bovine serum and penicillin-streptomycin (100 U/ml). K562 cells were cultured in IMDM with GlutaMAX supplemented with 10% fetal bovine serum, penicillin-streptomycin (100 U/ml) and 1× MEM non-essential amino acids (0.1 mM each; Thermo Fisher Scientific, 11140050). All cells were maintained at 37 °C in 5% CO₂ and tested negative for mycoplasma.

For doxycycline-inducible constructs, expression was induced with 1 μg/ml doxycycline for 14-24 h, as indicated in the figure legends. Where indicated, cells were treated with the proteasome inhibitor MG-132 (10 or 20 μM), the E1 ubiquitin-activating enzyme inhibitor TAK-243 (1 or 2 μM), or the translation inhibitor cycloheximide (100 μg/ml) for the times specified in the legends.

### Antibodies

Antibodies for immunoblotting: rabbit anti-PJA2 (Cell Signaling Technology, #40180, 1:2000-4000), rabbit anti-PJA2 (Bethyl Laboratories, A302-991A, 1:5000), rabbit anti-USP9X (Cell Signaling Technology, #14898, 1:3000), rabbit anti-L1 ORF1p (Cell Signaling Technology, #88701, 1:5000), rabbit anti-L1 ORF2p (Abcam, ab263071, 1:3000), rabbit anti-TASOR (Atlas, HPA006735, 1:5000), rabbit anti-MOV10 (Bethyl Laboratories, A301-571A,1:2000), rabbit anti-H3 (Abcam, ab1791, 1:5000), rabbit anti-H4 (Abcam, ab7311, 1:5000), rabbit anti-GAPDH (Cell Signaling Technology, #2118, 1:5000), mouse anti-6xHis (Covance, #MMS-156, 1:2000), rabbit anti-mCherry (Cell Signaling Technology, #43590, 1:2000), mouse anti-GFP N86/8 (Thermo Fisher Scientific, 75-131, 1:5000), Strep-Tactin-HRP (IBA LifeSciences, 2-1502-001, 1:3000), StrepMAB-Classic HRP (IBA LifeSciences, 2-1509-001, 1:3000), anti-B-actin-peroxidase mouse monoclonal (Sigma-Aldrich, A3854, 1:10 000), anti-FLAG-M2-peroxidase mouse monoclonal (Sigma-Aldrich, A8592, 1:5000), anti-HA-peroxidase rat monoclonal (Roche, 12013819001, 1:10 000). Horseradish peroxidase (HRP)-conjugated secondary antibodies for immunoblotting were obtained from Jackson ImmunoResearch: Peroxidase AffiniPure Goat Anti-Rabbit IgG (H+L) (111-035-144, 1:5000), Peroxidase AffiniPure Goat Anti-Mouse IgG (H+L) (115-035-146, 1:5000). Antibody for intracellular staining for flow cytometry: mouse anti-HA tag Alexa Fluor 647 (Cell Signaling, 3444, 1:100).

### FACS analysis and cell sorting

Live cells were analyzed on BD LSR II or BD FACSymphony and acquired with BD FACSDiva Software. Reporter expression was quantified as the geometric mean fluorescence intensity (gMFI) of GFP and iRFP and as the iRFP/GFP ratio. Data were analyzed in FlowJo v10.10.0 (FlowJo, LLC). Cell sorting was carried out on a BD FACSAria II or BD FACSAria Fusion (BD) with BD FACSDiva Software.

For intracellular HA staining, trypsinized HA-expressing and HA-negative cells were fixed in 2% PFA in PBS (10 min, room temperature), quenched in 0.25 M glycine in PBS (10 min), permeabilized in 0.1% Triton X-100 in PBS (10 min) and blocked in 2% BSA with 0.05% Triton X-100 in PBS (30 min). Cells were then stained with Alexa Fluor 647-conjugated anti-HA antibody (clone 6E2; Cell Signaling Technology, 3444; 1:100 in blocking buffer) for 45 min on ice, washed in PBS and analyzed.

### Transfection

HEK293T cells were transfected with TransIT-293 (Mirus) and HeLa-CCL2 cells with TransIT-HeLa MONSTER (Mirus) according to manufacturer’s instructions. Cells were typically analyzed 14-72 h after transfection, or up to day 6 for *Alu* retrotransposition assays.

### Stable cell line generation

#### PiggyBac-mediated integration of expression constructs

Reporter and rescue constructs were integrated using the piggyBac system. HEK293T, HeLa-CCL2 or K562 cells were co-transfected with piggyBac-transposon plasmid and piggyBac transposase-expression plasmid at a 5:1 ratio, using TransIT-293 (Mirus), TransIT-HeLa MONSTER (Mirus) or Lipofectamine LTX (Thermo Fisher Scientific), respectively, according to manufacturer instructions. Cells were selected with blasticidin (5 µg/ml), hygromycin (150 µg/ml) or puromycin (1.5 µg/ml), depending on the resistance marker, starting 2 days after transfection and continuing for at least 5 days.

#### Lentivirus production and transduction

Lentivirus was produced in HEK293T cells by co-transfecting the lentiviral transfer plasmid with the packaging and envelope plasmids psPAX2 and pMD2.G using TransIT-293. Supernatant was collected 48 h later, centrifuged at 300 g for 5 min and cleared through a 0.45 µm PES filter, and target cells were transduced in the presence of polybrene (4 µg/ml). Transduced cells were selected with blasticidin (5 µg/ml), hygromycin (150 µg/ml) or puromycin (2 µg/ml), depending on the resistance marker, starting 2 days after transduction.

#### CRISPR-Cas9 mediated gene disruption

HEK293T, HeLa-CCL2 and K562 cells were transfected with an individual sgRNA or pool of 2-3 sgRNAs cloned into a Cas9-expressing plasmid pSpCas9(BB)-2A-Puro, using TransIT-293 (Mirus), TransIT-HeLa MONSTER or Lipofectamine LTX (Thermo Fisher Scientific), respectively, according to the manufacturer’s protocol. Transfected cells were enriched by puromycin selection (2 µg/ml) for 24-48 h, starting 24 h after transfection. sgRNA sequences are listed in **Table S2.** Depletion of PJA2, USP9X, TASOR and MOV10 was verified by immunoblotting. All cell lines were maintained as polyclonal populations.

For initial validation experiments, CRISPR/Cas9-mediated gene knockout in HEK293T and K562 cells was performed by transducing cells expressing the piggyBac-reporter and lentiviral Cas9, with lentivirus encoding individual sgRNA targeting the gene of interest, cloned into pKLV-U6-sgRNA (BbsI)-pGK-Puro-2A-BFP. Transduced cells were selected with puromycin (2 µg/ml). sgRNA sequences are listed in **Table S2.**

#### CRISPR interference

For CRISPRi, sgRNAs targeting the PJA2 transcriptional start site or non-targeting control sgRNAs taken from the genome-wide CRISPRi library (*75*), were cloned into pLV hU6-sgRNA hUbC-dCas9-KRAB-T2a-mCherry, an all-in-one lentiviral vector encoding the sgRNA and dCas9-KRAB and selectable marker mCherry. Lentivirus was produced as described above, and HeLa-CCL2 and K562 cells stably expressing the codon-optimized L1-GFP retrotransposition reporter were transduced, and mCherry-positive cells were FACS sorted 4 days post transduction. Three independent PJA2-targeting and three non-targeting sgRNAs were used, each generating a separate population. PJA2 knockdown was verified by immunoblotting. sgRNA sequences are listed in **Table S2.**

### Genome-wide CRISPR/Cas9 screens

Screens were performed in HEK293T stably expressing Cas9 and the GFP-P2A-iRFP-ORF2p reporter with native ORF2 nucleotide sequence, and in K562 stably expressing Cas9 and codon-optimized reporter. Cas9 was introduced by lentiviral transduction. Cells were transduced with the pooled genome-wide sgRNA library (*39*) with 2 sgRNAs per gene at infectivity of ∼30% and a 500-fold coverage per sgRNA in the presence of polybrene 4 μg/ml. Library-containing cells were selected with 2 μg/ml puromycin starting 48 h after transduction for 3 days. Six days after transduction, reporter expression was induced with 1 μg/ml doxycycline for 14 h, and cells were sorted on a BD FACSAria into the top 1% GFP and top 1% iRFP/GFP ratio (HEK293T screen), or into 1% and the remaining 9% of the top 10% (K562 screen) by iRFP/GFP ratio. Genomic DNA was extracted from sorted and unsorted populations using Quick-DNA Miniprep Plus Kit (Zymo Research) and Puregene Cell kit (Qiagen), respectively. sgRNA cassettes were amplified and Illumina sequencing adaptors added by two sequential rounds of PCR followed by PCR purification with AMPure XP beads (Beckman Coulter). Next-generation sequencing was performed on a MiSeq System (Illumina) using custom primer for the HEK293T screen and on an AVITI (Element Biosciences) for the K562 screen. Primers are listed in **Table S3.**

For data analysis, reads were trimmed down to the variable sgRNA segment using Cutadapt (*76*) and aligned to an index of all sequences in the library using Bowtie2 (*77*). Read count statistics were generated with MAGeCK algorithm (*78*) using the robust rank aggregation (RRA) algorithm to identify genes enriched in each sorted population relative to the unsorted population.

### Retrotransposition assays

HeLa-CCL2 cells (non-targeting, PJA2 KO, MOV10 KO or TASOR KO CRISPR/Cas9 populations, or PJA2 KO cells reconstituted with the indicated PJA2 constructs) were plated in 12-well or 6-well plates and transfected the following day, as adherent cells, with TransIT-HeLa MONSTER (Mirus) according to the manufacturer’s instructions, using 1 µg (12-well) or 2 µg (6-well) of total DNA per well. For *Alu* retrotransposition, cells were transfected with a single plasmid encoding the *Alu* reporter and the helper (ORF2p or full-length L1 of native or codon-optimized sequence or a reverse transcriptase-dead D702A ORF2p control) and an mCherry plasmid at a 9:1 ratio (0.9 µg and 0.1 µg per well of a 12-well plate). The percentage of GFP-positive cells among mCherry-positive cells was measured by flow cytometry at the indicated times after transfection (2-6 days).

For L1 retrotransposition assays by transient transfection, cells were transfected with the L1-GFP reporter (native or codon-optimized) and the mCherry plasmid at 9:1 ratio. The percentage of GFP-positive cells among mCherry-positive cells was measured by flow cytometry at the indicated times after transfection (2-4 days).

For L1 retrotransposition assays in stable reporter cell lines, HeLa-CCL2 and K562 cells stably expressing the codon-optimized L1-GFP reporter were transduced for CRISPRi as described above (Fig. S12C), and the percentage of GFP-positive cells was measured by flow cytometry at day 4 after transduction. For Fig. S12A, HeLa-CCL2 cells stably expressing the reporter were transfected with pSpCas9(BB)-2A-Puro encoding PJA2-targeting or non-targeting sgRNAs, and GFP-positive cells were measured at days 2 and 4 after doxycycline induction.

### Viability, clonogenic and growth competition assays

#### Viability assay

HEK293T non-targeting or PJA2 KO populations stably expressing doxycycline-inducible untagged wild-type or EN-/RT- mutant (D205A/D702A) ORF2p were plated in white opaque-walled 96-well plates at 3 × 10⁴ cells per well. The next day, cells were induced with doxycycline (1 µg/ml) for 24 h or left uninduced. Viability was measured with the CellTiter-Glo 2.0 Luminescent Cell Viability Assay (Promega) according to the manufacturer’s instructions, and luminescence was recorded on a Tecan Infinite M1000 PRO. Values were normalized to uninduced non-targeting cells. Each experiment included three technical replicates; n = 3 independent experiments.

#### Clonogenic assay with crystal violet

HEK293T non-targeting or PJA2 KO populations stably expressing doxycycline-inducible untagged, codon-optimized wild-type or EN-/RT- mutant (D205A/D702A) ORF2p were plated in 24-well plates at 5 × 10⁴ cells per well. The next day, cells were induced with doxycycline (1 µg/ml) for 24 h or left uninduced, then re-seeded at a 1:2.5 dilution in doxycycline-free medium on poly-D-lysine-coated plates and allowed to recover for 7 days. Colonies were fixed in 4% formaldehyde for 10 min at room temperature and stained with 1% crystal violet in water. The dye was dissolved in 10% acetic acid, and absorbance was measured at 590 nm on a Tecan Infinite M1000 PRO and normalized to uninduced non-targeting cells.

#### Competition assay

BFP-labeled non-targeting HEK293T cells, generated by transduction with the pHRSIN-SFFV-BFP lentiviral vector and sorted to purity, were mixed 1:1 with unmarked PJA2 KO cells and plated in a 12-well plate. The next day, cells were transfected with 1 µg of a plasmid encoding untagged, codon-optimized wild-type or EN-/RT- mutant (D205A/D702A) ORF2p, or a no-insert plasmid, using TransIT-293 (Mirus). Cells were passaged at 1, 2 and 5 days after transfection, when samples were taken for flow cytometry, and the percentage of BFP-negative (PJA2 KO) cells was measured.

### Immunoblotting

#### Whole-cell lysate preparation

For whole-cell protein extraction, cell pellets were resuspended in lysis buffer (10 mM Tris-HCl, pH 7.4, 1% SDS), boiled at 98 °C for 10 min, sonicated briefly (∼2 min) in a water-bath sonicator and boiled again for 5 min. Protein concentrations were determined on a NanoDrop and adjusted to equal levels before addition of Laemmli sample buffer to 1x.

#### Subcellular fractionation

HEK293T cells expressing HA-tagged ORF2p from the GFP-P2A-iRFP reporter were induced with doxycycline for 16 h. Cells were washed twice with ice-cold PBS, pelleted (420 *g*, 5 min), resuspended in 1 ml ice-cold HLB+N (10 mM Tris-HCl, pH 7.5, 10 mM NaCl, 2.5 mM MgCl₂, 0.5% NP-40) with protease inhibitors and incubated on ice for 5 min. The lysate was underlaid with 0.25 ml HLB+NS (HLB+N with 10% sucrose) and centrifuged (420 *g*, 5 min), and the supernatant was collected as the cytosolic fraction. The nuclear pellet was resuspended in 100 µl NUN1 buffer (20 mM Tris-HCl, pH 7.9, 75 mM NaCl, 0.5 mM EDTA, 50% glycerol), and 0.6 ml NUN2 buffer (20 mM HEPES-KOH, pH 7.6, 300 mM NaCl, 0.2 mM EDTA, 7.5 mM MgCl₂, 1% NP-40, 1 M urea) was added with vigorous vortexing. Samples were incubated on ice for 15 min, with vortexing every 3-4 min, and centrifuged (400 *g*, 3 min). The supernatant was collected as the nucleoplasmic fraction and the pellet as the chromatin fraction, which was further solubilized in 10 mM Tris-HCl, pH 7.4 and 1% SDS by water-bath sonication and boiling. Fractions were adjusted to 1×Laemmli buffer and analyzed by immunoblotting.

#### Immunoblotting

Proteins were separated by SDS-PAGE using NuPAGE 4-12% Bis-Tris gels with NuPAGE MOPS SDS running buffer (Thermo Fisher Scientific). Following electrophoresis, proteins were transferred onto 0.2 μm nitrocellulose membrane (Thermo Fisher Scientific) by wet transfer in Tris-glycine transfer buffer (25 mM Tris, 192 mM glycine, 0.1% SDS, 20% methanol) at 90 V for 90 min. Membranes were blocked in Tris-buffered saline containing 0.1% Tween-20 (TBS-T) and 5% milk for at least 30 min at room temperature, then incubated with primary antibodies or HRP-conjugated antibodies diluted in blocking buffer overnight at 4 °C. Membranes were washed three to five times for 5 min each with TBS-T under gentle agitation and incubated with HRP-conjugated secondary antibodies diluted in blocking buffer for 1 h at room temperature. After three to five additional washes with TBS-T, protein bands were detected with SuperSignal West Dura Extended Duration Substrate, SuperSignal West Femto Maximum Sensitivity Substrate or Pierce ECL Western Blotting Substrate (all Thermo Fisher Scientific) and imaged on a Bio-Rad ChemiDoc imaging system, with exposure times optimized for each protein of interest.

### Cycloheximide chase

Cells stably expressing the GFP-P2A-iRFP-ORF2p-HA reporter (K562 or HEK293T CRISPR/Cas9 populations, as indicated) were induced with doxycycline for 16 h, after which translation was blocked with 100 µg/ml cycloheximide, in the presence or absence of 2 µM TAK-243 where indicated. Cells were collected at 0, 1, 2 and 5 h and analyzed by immunoblotting. ORF2p band intensities were quantified in Image Lab (Bio-Rad), normalized to actin and to the initial (0 h) level, and fitted with a one-phase exponential decay in GraphPad Prism v11 to obtain half-lives. Decay rates were compared with an extra sum-of-squares F test.

### Immunoprecipitation

Cells were washed with PBS, collected in PBS, pelleted (600 *g*, 3 min) and lysed in buffer (50 mM HEPES, 150 mM NaCl, 2 mM MgCl₂, 0.5% NP-40, 1 mM DTT, 1× protease inhibitor cocktail) for 10 min on ice. Lysates were cleared by centrifugation (16,000 *g*, 5 min, 4 °C), and 0.5-2% of the lysate was kept as input. Cleared lysates were incubated for 1.5–2 h at 4 °C on a rotating wheel with equilibrated anti-HA magnetic beads (Pierce, Thermo Fisher Scientific), anti-FLAG M2 magnetic beads (Sigma-Aldrich) or Strep-Tactin resin (IBA LifeSciences). Beads were washed four times for 2 min with lysis buffer and transferred to a fresh tube before elution. Bound proteins were eluted with 200 µg/ml FLAG peptide for 1 h at room temperature (anti-FLAG) or 50 mM biotin in PBS (Strep-Tactin, Fig. S4B), or in 1× Laemmli sample buffer (all other immunoprecipitations and pulldowns).

For Fig. 2E and Fig. 4A, beads were washed with lysis buffer containing 200 mM NaCl and for Fig. 3C and 3G lysis, binding and washes were all performed with 200 mM NaCl. For RNase treatment, cleared lysates were incubated for 10 min at 30 °C with or without 100 µg/ml RNase A before immunoprecipitation, and RNA depletion (87%) was measured by Qubit after TRIzol isolation of RNA from input and flow-through samples.

Doxycycline and MG-132 treatments for individual immunoprecipitations were as follows. Fig. 2E: cells were induced with doxycycline for 16 h (ORF2p) or 4 h (ORF1p and empty reporter), with 10 µM MG-132 added for the final 4 h. Fig. 2, J and K: cells were treated with 10 µM MG-132 for 2 h before lysis. Fig. 3A: ORF2p expression was induced with doxycycline for 14 h. Fig. 3C: ORF2p expression was induced with doxycycline for 14 h, with 10 µM MG-132 added for the final 4 h. Fig. 3G: ORF2p-expressing cells were induced with doxycycline for 16 h, with 10 µM MG-132 added for the final 4 h, whereas cells expressing the other HA-tagged proteins were induced with doxycycline together with 10 µM MG-132 for 4 h. Fig. 4A: cells were transiently transfected and induced with doxycycline throughout the 48 h, with 20 µM MG-132 added for the final 3 h before lysis. Fig. S4B: cells were transfected and induced with doxycycline for 24 h.

### Ubiquitination assays

For ORF2p, HEK293T cells stably expressing the GFP-P2A-iRFP-ORF2p-HA reporter were plated in 6-well plates and co-transfected using TransIT-293 (Mirus) with 1 µg of 6×His-ubiquitin and 1 µg of Twin-Strep-tagged wild-type or catalytically inactive (C634A/C671A) PJA2, and reporter expression was induced with doxycycline for 24 h. For ORF1p and TERT, HEK293T cells were plated in 6-well plates and co-transfected with 1 µg of the GFP-P2A-iRFP-HA reporter encoding the substrate (HA-ORF1p or HA-TERT), 0.5 µg of Twin-Strep-tagged wild-type or catalytically inactive PJA2 and 0.5 µg of 6×His-ubiquitin, in the presence of doxycycline. In all cases, cells were treated with 10 µM MG-132 for 3 h, 24 h after transfection, and then lysed in denaturing buffer (30 mM Tris, pH 8.0, 7 M urea, 2 M thiourea, 4% CHAPS) and boiled for 5 min with gentle vortexing. Lysates were cleared by centrifugation (15,000 *g*, 10 min) and incubated with 25 µl HisPur Ni-NTA resin (Thermo Fisher Scientific) for 30 min at room temperature with gentle mixing. The resin was pelleted, washed twice with denaturing lysis buffer adjusted to pH 6.3, and bound proteins were eluted in 1× Laemmli sample buffer. Inputs (1% of cleared lysate) and eluates were analyzed by immunoblotting.

### Protein purification and *in vitro* binding assay

#### Expression and purification of human ORF2p

Human ORF2p was prepared as described (*53*). Briefly, codon-optimized human ORF2p was expressed in Tni (Hi5) insect cells using the Bac-to-Bac expression system (Invitrogen). Cells were harvested 72 hours post-infection, resuspended in lysis buffer (20 mM HEPES-NaOH pH 8.0, 2 mM MgCl_2_, 0.2 mM EGTA, 10% v/v glycerol, 1 mM DTT, 1 mM PMSF, cOmplete Protease Inhibitor tablet (Roche)) and subjected to three freeze-thaw cycles. Salt concentration was adjusted to 150 mM NaCl before clarification then flash-frozen in liquid nitrogen for storage at −80 °C.

For purification lysates were thawed, supplemented with 400 mM ammonium sulfate, 15 μL BioLock/mL and filtered (0.22 μm) before purification over Strep-TactinXT resin (Cytiva). The resin was washed extensively (25 mM HEPES-NaOH pH 8.0, 400 mM (NH_4_)_2_SO_4_, 1 mM MgCl_2_, 10 µM ZnCl_2_, 1 mM DTT, 1 mM PMSF) before elution with 50 mM Biotin. Strep-TactinXT eluate was diluted and loaded over a 1 mL HiTrap HP SP column (Cytiva) and eluted with a linear gradient to 1.2 M ammonium sulfate. Each fraction was tested for TPRT activity and active fractions were pooled, adjusted to 10% (v/v) glycerol, flash-frozen and stored at −80 °C. The final A260/A280 UV absorbance ratio indicates that purified protein was free of contaminating nucleic acids.

#### Expression and purification of human PJA2

Codon-optimized human PJA2 was cloned into a pACEBac baculovirus transfer vector with an N-terminal 8-His-Twin Strep-MBP-SUMO* tag. Bacmid production, protein expression and lysis were performed as described above.

Lysate was purified over Strep-TactinXT resin in the same manner as ORF2p. The resulting eluate was dialyzed in 1 L of buffer (25 mM HEPES-NaOH pH 8.0, 100 mM NaCl, 30 mM Imidazole, 10 μM ZnCl2, 1 mM PMSF, 0.01% IGEPAL CA-630, 1 mM DTT) along with 1:10 ratio of SUMOstar protease (LifeSensors) to cleave the tags. The following day, the dialysate was passed over 1 mL of HisTrap Nickel resin (Cytiva), before binding to a 1 mL HiTrap HP Q ion-exchange column. Tagless PJA2 was eluted with a linear gradient to 1 M NaCl and then polished by SEC over a 10/300 Superose 6 increase column. Peak fractions were adjusted to 10% (v/v) glycerol, flash-frozen and stored at −80 °C. The final A260/A280 UV absorbance ratio indicates that purified protein was free of contaminating nucleic acids.

#### In vitro binding assay

40 μL of purified ORF2p was diluted to a concentration of 350 nM in binding buffer A (25 mM HEPES-NaOH pH 8.0, 400 mM ammonium sulfate, 2 mM MgCl2, 10 μM ZnCl2) and incubated with MagStrep Strep-TactinXT beads (IBA) for 1 hour at 4 °C with gentle stirring. Beads were washed three times with binding buffer A, then three times with binding buffer B (25 mM HEPES-NaOH pH 8.0, 150 mM KOAc, 2 mM MgCl2, 10 μM ZnCl2), followed by incubation with 1 μM of purified PJA2. Beads were washed three times with binding buffer B and eluted with 20 μL of buffer with 50 mM biotin for 40 minutes at 30 °C in a thermomixer. Fractions were taken at each stage and visualized by SDS-PAGE and silver staining.

*In vitro* binding assay with pA(30) RNA 1 μM of pA(30) RNA was added to 40 μL of purified ORF2p at 350 nM, and the assembly mix was dialyzed over assembly buffer (25 mM HEPES-NaOH pH 8.0, 500 mM KOAc, 2 mM MgCl2, 10 μM ZnCl2) at 4 °C for 2 hours to buffer exchange. The assembly mix was then incubated at 37 °C for another 30 minutes to assemble the ORF2p-RNA complex. The RNP was then incubated with MagStrep Strep-TactinXT beads (IBA) as described above and washed 3 times with assembly buffer. PJA2 was also incubated, washed, and the beads eluted as described above to assess the pulldown of PJA2. ORF2p was dialyzed in the absence of pA(30) RNA and used for binding experiments as a control.

### Proteomics

#### Cell culture and experimental setup

HEK293T cells stably expressing the GFP-P2A-iRFP-ORF2p reporter (codon-optimized sequence) were cultured in 15-cm dishes in high-glucose DMEM with GlutaMAX supplemented with 10% fetal bovine serum and penicillin-streptomycin (100 U/ml) at 37 °C in 5% CO₂.

Two experiments were performed, each in biological triplicate (independent CRISPR/Cas9 populations or independent transfections for overexpression conditions). In the first, five conditions were compared: (1) non-targeting control cells, a CRISPR/Cas9 population generated with a non-targeting sgRNA; (2) PJA2 knockout cells (KO), generated with a PJA2-targeting sgRNA (sg31); and non-targeting control cells transfected with pcDNA3.1 plasmids encoding (3) BFP only (EV), (4) wild-type FLAG-PJA2 (OE) or (5) catalytically inactive C634A/C671A FLAG-PJA2 (OE CC mutant). For overexpression, ∼14 × 10⁶ cells per 15-cm dish were seeded and reverse-transfected with 25 µg of plasmid DNA using TransIT-293 (Mirus). diGly enrichment was performed for control and PJA2 KO cells. Reporter expression was induced with doxycycline (1 µg/ml) for 16 h, and cells were harvested 24 h after seeding, pelleted and snap-frozen in liquid nitrogen.

In the second experiment, polyclonal USP9X KO cells, generated with a mix of USP9X-targeting sgRNAs, were compared with non-targeting control cells generated in parallel from the same parental line, and only the total proteome was analyzed in the absence of reporter induction. sgRNA sequences are listed in **Table S2.**

#### Sample preparation

Frozen cell pellets were lysed by vortexing in 400 µL lysis buffer (4 M guanidinium isothiocyanate, 50 mM HEPES NaOH, pH 8.5, 5 mM TCEP, 20 mM chloroacetamide (CAA), 1% (v/v) N-lauroylsarcosine, 5% (v/v) isoamyl alcohol, and 40% (v/v) acetonitrile), adapted from Potel et al. (2025) (*79*). Lysates were incubated for 10 min at room temperature and clarified by centrifugation at 21,000 g for 10 min. The supernatant was transferred to a fresh tube and incubated for 1 h at 300 rpm. Protein concentration was determined by tryptophan assay. For diGly enrichment, 3 mg protein (in a total volume of 80 µL) was loaded onto a 0.45-µm filter plate and precipitated by adding 220 µL 100% acetonitrile for 10 min at room temperature. Precipitates were collected by centrifugation at 1,000 g for 1 min to remove excess acetonitrile, washed twice with acetonitrile and 70% ethanol, and centrifuged again. After drying, proteins were resuspended in 200 µL 50 mM triethylammonium bicarbonate (TEAB) and digested with trypsin at a 1:25 (enzyme:protein) ratio overnight at room temperature with shaking at 600 rpm. Peptides were recovered by centrifugation at 1,000 g for 1 min. Afterwards, peptide concentration was measured. For full-proteome analysis, 10 µg protein was immediately aliquoted and dried, and 2 mg peptide per sample was subjected to diGly peptide enrichment using the PTMScan® HS Ubiquitin/SUMO Remnant Motif Kit (Cell Signaling Technology, Cat. No. 59322) according to the manufacturer’s instructions. Enriched peptides were desalted using OASIS plates according to the manufacturer’s instructions, dried in a SpeedVac, and stored at −20 °C until LC-MS/MS analysis.

#### Measurement

Peptides were resuspended in a resuspension buffer (4% acetonitrile, 1% formic acid). 500 ng of full proteome peptide was subjected to analysis. diGly peptides for ubiquitinome analysis were resuspended in 10 µL of the resuspension buffer; of which 5 µL were injected. For analysis, a Vanquish Neo UHPLC system (Thermo Fisher Scientific) equipped with a trapping cartridge (µ-Precolumn C18 PepMap™ 100, 300 µm i.d. × 5 mm, 5 µm particle size, 100 Å pore size; Thermo Fisher Scientific) and an analytical column (Aurora Ultimate 25 cm x 75 µm XT C18 UHPLC packed emitter column, Ionopticks) was coupled to an Orbitrap Astral™ mass spectrometer (Thermo Fisher Scientific). Samples were loaded using 0.05% trifluoroacetic acid (TFA) in water in combined control mode. After switching in-line with the analytical column, which was pre-equilibrated with solvent A (3% dimethyl sulfoxide [DMSO], 0.1% formic acid in water), the peptides were eluted at a flow rate of 0.3 µL/min using a gradient of increasing solvent B concentration (3% DMSO, 0.1% formic acid in acetonitrile).

The Orbitrap Astral™ was equipped with a Nanospray Flex™ ion source and operated in positive ion mode. Peptides were introduced into the instrument with a spray voltage of 1.8 kV. The capillary temperature was maintained at 280 °C. Full MS (MS1) scans were acquired in profile mode over an m/z range of 430–680 (full proteome) or 380-980 (ubiquitinome), with a resolution of 240,000 at m/z 200 in the Orbitrap. The automatic gain control (AGC) target was set to ‘custom’ with a normalized AGC target of 500% and a maximum ion injection time of 5 ms. Data-independent acquisition (DIA) was performed across a precursor mass range of 430–680 m/z (full proteome) or 380-980 m/z (ubiquitinome), using 2 m/z isolation windows. MS/MS scans were acquired in centroid mode over a scan range of 145–2000 m/z, with a maximum ion injection time of 5 ms (full proteome) or 3.5 ms (ubiquitinome) in the Astral analyzer. The AGC target for DIA was set to ‘custom’, with a normalized value of 500%. A normalized higher-energy collisional dissociation (HCD) energy of 25% (full proteome) or 27% (ubiquitinome) was applied for fragmentation.

#### Analysis

Raw files were analyzed using DIA-NN 2.2.0 (*80*) with directDIA module using an in-silico DIA-NN predicted spectral library (Trypsin as protease; C carbamidomethylation and N-terminal M excision; Protein N-terminal acetylation and Oxidation on Methionine enabled; 2 missed cleavages). The spectral library was generated from fasta files downloaded from UniProt (Human: UniProt 2022 release, 20,594 sequences). The DIA-NN search used the following parameters: Precursor FDR (%) = 1; Mass accuracy, MS1 accuracy, and Scan window = 0; Use isotopologues; match between runs enabled; No shared spectra; Proteotypicity: Genes, Machine learning: NNs (cross-validated); Quantification strategy: QuantUMS (high precision); Cross-run normalization: RT-dependent; Library generation: IDs, RT and IM profiling; Speed and RAM usage: optimal results. For diGly analysis, the 99% confidence table was used. diGly-site quantification tables were filtered to retain sites detected in at least two of three replicates in ≥2 experimental conditions. diGly peptide intensities were normalized using the following equation:

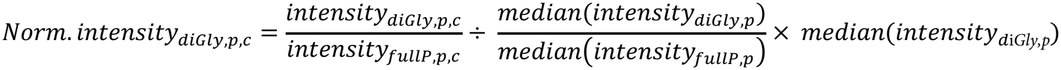

where *diGly* corresponds to diGly peptides, *fullP* to full proteome, *p* to protein, and *c* to condition. The resulting normalized diGly peptide intensities were normalized using variance stabilizing normalization (VSN). Differential expression changes were calculated using the VSN-normalized intensities using limma (*81*). A linear model was fit with condition as the main effect and replicate included as an additive covariate (design: ∼ 0 + condition + replicate). Pairwise contrasts were tested using empirical Bayes moderation. *p*-values were adjusted for multiple testing using the Benjamini–Hochberg method. For the analysis of the differential expression in the full proteomes, only VSN-normalization followed by limma analysis was performed using the same design as described above.

### AlphaFold2 and ConSurf

AlphaFold2-Multimer (*82*, *83*) was used with default parameters to predict the structure of the full-length PJA2–USP9X complex. The highest-ranked model is presented in the main figure, and predicted aligned error (PAE) plots for all five predicted models are shown in the supplementary figure.

Evolutionary conservation of PJA2 and USP9X was assessed using the ConSurf server (*52*).

### Statistics and reproducibility

Statistical analyses were performed in GraphPad Prism v11. Data are mean ± SD unless stated otherwise. Statistical details, including the test used, sidedness, multiple-comparison adjustments, sample sizes (n) and replicate types, are reported in the figure legends; n refers to independent biological replicates unless stated as technical replicates. Half-lives from cycloheximide chases were estimated by one-phase exponential decay fits. Statistical analysis of the proteomic and diGly data is described in the Proteomics section.

The following panels show representative data from at least two independent experiments with similar results: 1C, 2G, 2J, 2K, 3A, 3C, 3D, 4B, S1F, S4B, S4C, S5A, S6B, S6D, S7A, S7B, S7C, S8A, S9A, S11A, S11C, S11G. The following panels show representative data from at least three independent experiments with similar results: 1B, 1D, 1E, 2B, 2D, 2E, 2F, 2H, 2I, 2P, 3B, 3G, 3H, 4A, 4D, 4G, S1B, S3A, S9C, S9G, S10C. The experiments in 1F, 4H, 4I, S1E, S2A, S2B, S2E, S4D, S11F, S11I, S11J, S11K, S11L, S12A, S12B and S12C were performed once, but the results were validated with orthogonal approaches, different cell lines or different time points. The experiments in S2C, S6F, S7D, S9B, S9D, S11D and S11E were performed once but were internally controlled for positive and negative results.

---

**Fig. S1:**
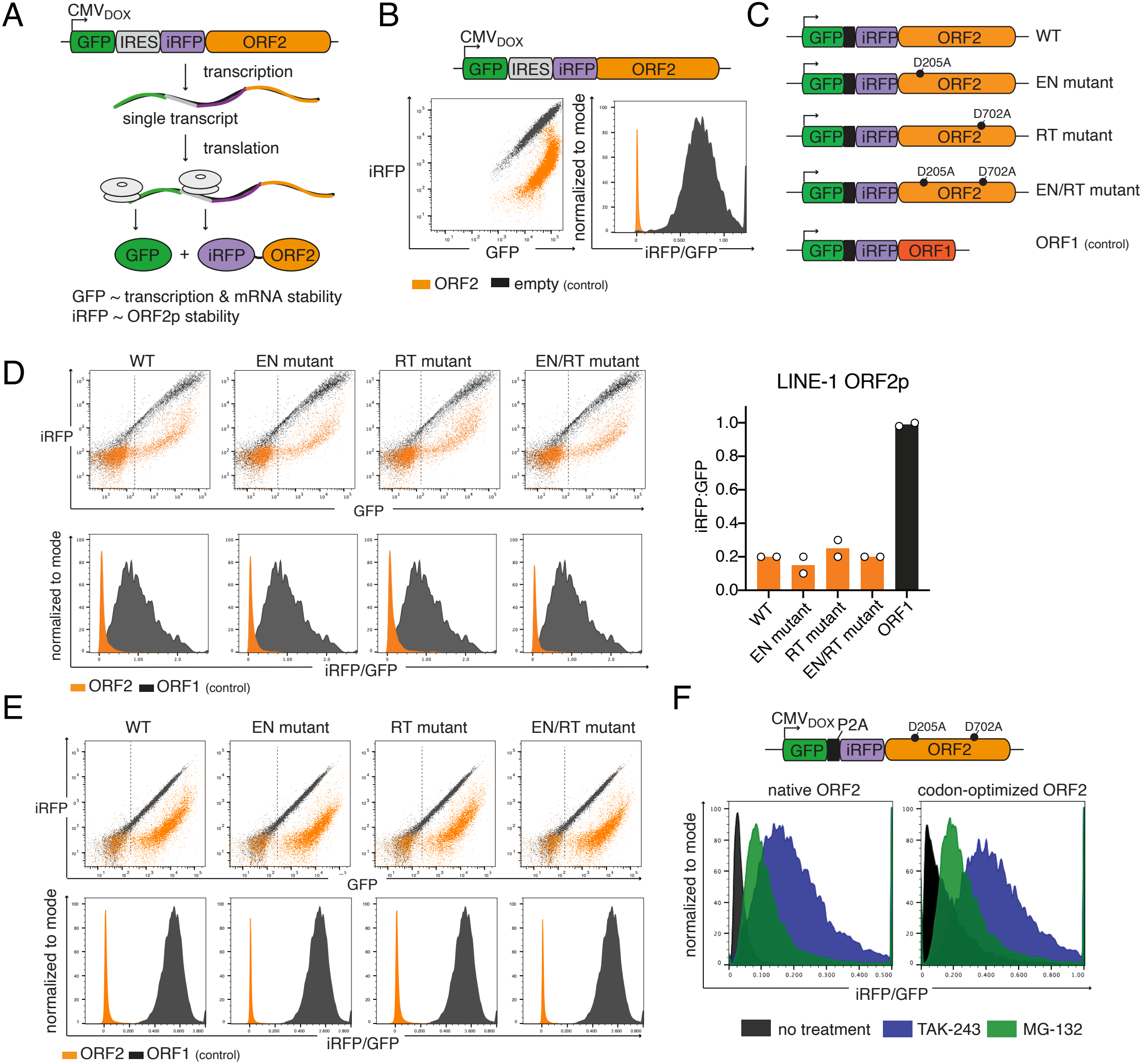
Validation of dual-fluorescence ORF2p reporters. **(A)** Schematic of the GFP-IRES-iRFP-ORF2p reporter. **(B)** Flow cytometry dot plots of iRFP versus GFP fluorescence (left) and histograms of the iRFP/GFP ratio (right) in HEK293T cells expressing the GFP-IRES-iRFP reporter with ORF2p or no insert, induced with doxycycline for 14 h. **(C)** Schematics of the GFP-P2A-iRFP-ORF2p reporter indicating the positions of EN- (D205A), RT- (D702A), or EN-/RT- catalytic mutations. **(D)** Left: flow cytometry dot plots of iRFP versus GFP fluorescence (top) and histograms of the iRFP/GFP ratio (bottom) in HEK293T cells transiently transfected with the GFP-P2A-iRFP-ORF2p reporter carrying wild-type ORF2p or the indicated catalytic mutants, with the ORF1p reporter as a control, induced with doxycycline for 14 h. Dotted line indicates the GFP gate defining transfected cells. Right: quantification of the iRFP/GFP ratio. Data are mean ± SD from n = 2 biological replicates. **(E)** Top: flow cytometry dot plots of iRFP versus GFP fluorescence in HEK293T cells stably expressing the GFP-P2A-iRFP-ORF2p reporter with wild-type ORF2p or the indicated catalytic mutants, with the ORF1p reporter as a control, induced with doxycycline for 14 h. Bottom: histograms of the iRFP/GFP ratio. **(F)** Histograms of the iRFP/GFP ratio in HEK293T cells expressing the GFP-P2A-iRFP-ORF2p reporter with the native or codon-optimized ORF2p sequence, left untreated or treated with 10 µM MG-132 or 2 µM TAK-243 simultaneously with doxycycline induction for 14 h.

**Fig. S2:**
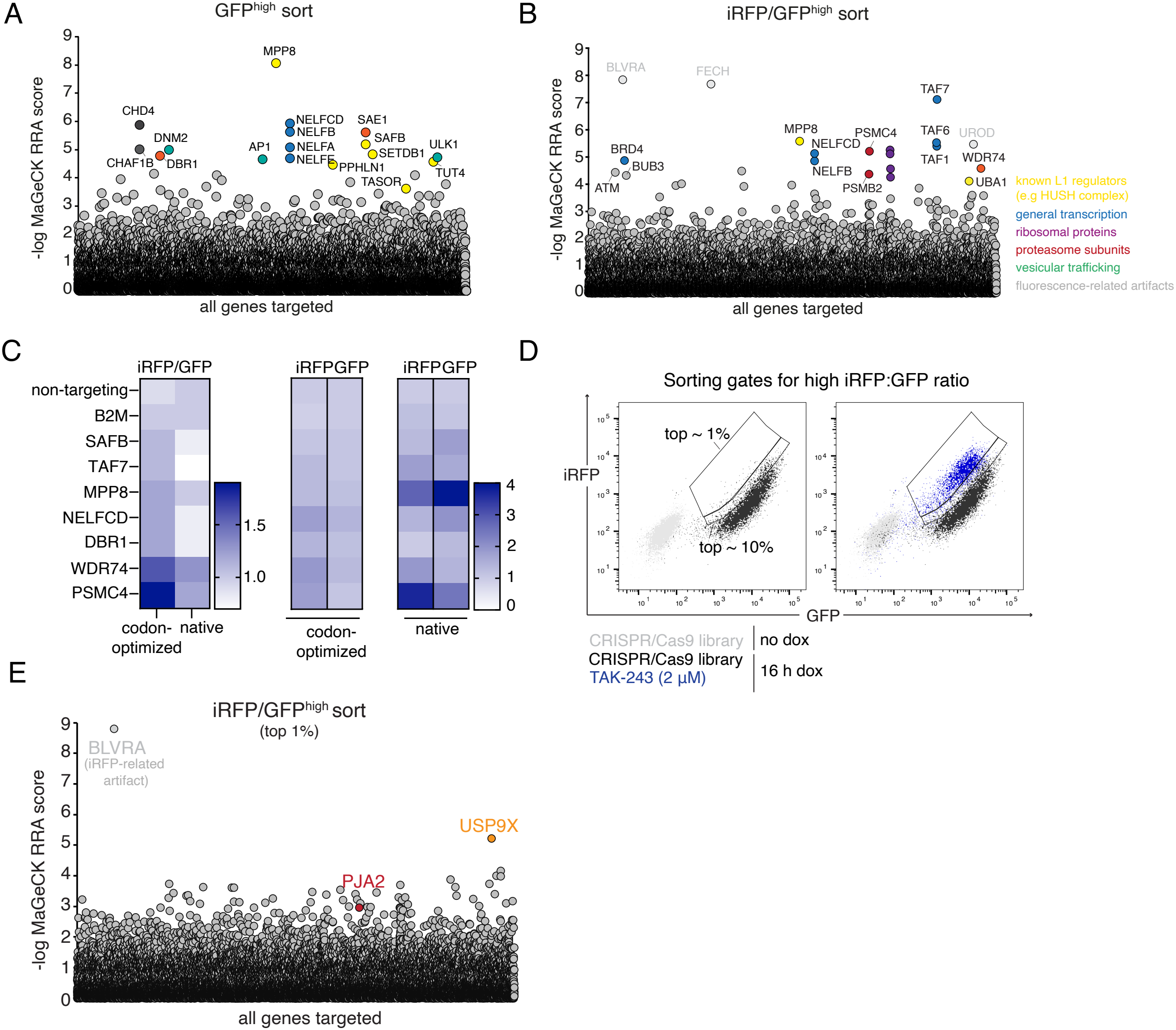
CRISPR screens with native and codon-optimized ORF2p reporters. Gene-level enrichment from the genome-wide CRISPR screen in HEK293T cells expressing the GFP-P2A-iRFP-ORF2p reporter with the native ORF2p sequence, in the top 1% of cells sorted by GFP **(A)** or iRFP/GFP ratio **(B)**, relative to the unsorted population. Data are shown as −log₁₀(MAGeCK RRA score) for positive selection, with genes ordered alphabetically. Genes labelled as fluorescence-related artefacts likely affect iRFP signal independently of ORF2p, either by altering biliverdin availability (BLVRA) or through accumulation of fluorescent porphyrin intermediates (UROD, FECH). **(C)** Validation of selected screen hits. Heatmaps of iRFP, GFP and iRFP/GFP signal in HEK293T cells expressing the GFP-P2A-iRFP-ORF2p reporter with the native or codon-optimized ORF2p sequence, following individual CRISPR/Cas9 knockout of the indicated genes. Color represents fold change relative to non-targeting sgRNA. Data are representative of two independent experiments. **(D)** Flow cytometry dot plots of iRFP versus GFP fluorescence in K562 cells expressing the codon-optimized GFP-P2A-iRFP-ORF2p reporter, showing the top 1% and top 10% iRFP/GFP gates used for sorting. TAK-243-treated cells are shown to indicate the shift expected upon ORF2p stabilization. **(E)** Gene-level enrichment from the genome-wide CRISPR screen in K562 cells expressing the codon-optimized GFP-P2A-iRFP-ORF2p reporter, in the top 1% of cells by iRFP/GFP ratio relative to the unsorted population. Data are shown as −log₁₀(MAGeCK RRA score) for positive selection, with genes ordered alphabetically.

**Fig. S3:**
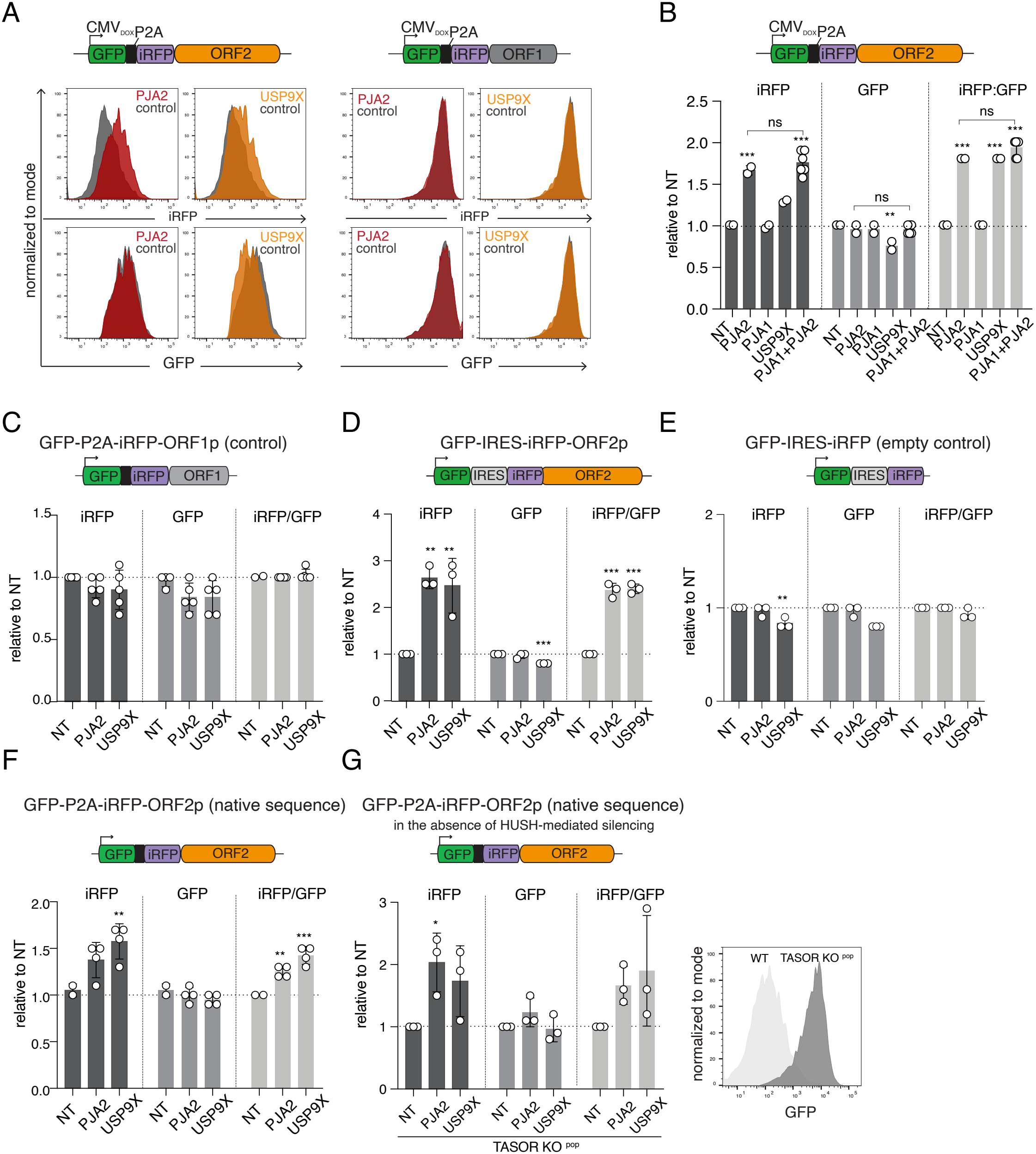
Validation of PJA2 and USP9X as ORF2p regulators across reporter designs and sequence contexts. **(A)** Flow cytometry histograms of GFP and iRFP fluorescence in HEK293T cells expressing the GFP-P2A-iRFP-ORF2p or GFP-P2A-iRFP-ORF1p reporter, in CRISPR/Cas9 populations with non-targeting, PJA2- or USP9X-targeting sgRNAs, induced with doxycycline for 14 h. **(B)** Quantification of GFP, iRFP and iRFP/GFP geometric mean fluorescence intensity (gMFI) in HEK293T cells expressing the GFP-P2A-iRFP-ORF2p reporter, in CRISPR/Cas9 populations with non-targeting, PJA1-, PJA2-, USP9X-targeting sgRNAs, or combined PJA1 and PJA2 sgRNAs, relative to non-targeting control. Data are mean from n= 2 (NT, PJA2, USP9X, PJA1)-8 (PJA2+PJA1) biological replicates. One-way ANOVA with Dunnett’s multiple comparisons test against NT sgRNA adjusted p-values: iRFP, 0.0004 (PJA2), <0.0001 (PJA2+PJA1); GFP, 0.006 (USP9X); iRFP/GFP, <0.0001 (PJA2), <0.0001 (USP9X), <0.0001 (PJA2+PJA1). Comparison of PJA2 and PJA1+PJA2 by unpaired two-tailed t-test showed no significant difference for any parameter. **(C)** Quantification of GFP, iRFP and iRFP/GFP gMFI in HEK293T cells expressing the GFP-P2A-iRFP-ORF1p reporter, in CRISPR/Cas9 populations with non-targeting, PJA2- or USP9X-targeting sgRNAs, relative to non-targeting control. Data are mean from n=3-5 biological replicates. **(D, E)** Quantification of GFP, iRFP and iRFP/GFP gMFI in HEK293T cells expressing the GFP-IRES-iRFP-ORF2p **(D)** or GFP-IRES-iRFP **(E)** reporter, in CRISPR/Cas9 populations with non-targeting, PJA2- or USP9X-targeting sgRNAs, relative to non-targeting control. Data are mean ± SD from n = 3 biological replicates. One-way ANOVA with Dunnett’s multiple comparisons test against NT sgRNA adjusted p-values for D: iRFP, 0.0027 (PJA2), 0.0047 (USP9X); GFP, 0.006 (USP9X); iRFP/GFP, <0.0001 (PJA2), <0.0001 (USP9X); for E: iRFP (USP9X) 0.0088. **(F)** Quantification of GFP, iRFP and iRFP/GFP gMFI in wild-type HEK293T cells expressing the GFP-P2A-iRFP-ORF2p reporter with the native ORF2p sequence, in CRISPR/Cas9 populations with non-targeting, PJA2- or USP9X-targeting sgRNAs, relative to non-targeting control. Data are mean from n=2-4 biological replicates. One-way ANOVA with Dunnett’s multiple comparisons test against NT sgRNA adjusted p-values: iRFP, 0.0187 (USP9X); iRFP/GFP, 0.0095 (PJA2), 0.005 (USP9X). **(G)** As in (F), in cells lacking the HUSH component TASOR. Right: histograms of GFP fluorescence confirming transcriptional de-repression of the reporter. One-way ANOVA with Dunnett’s multiple comparisons test against NT sgRNA adjusted p-values: iRFP, 0.439.

**Fig. S4:**
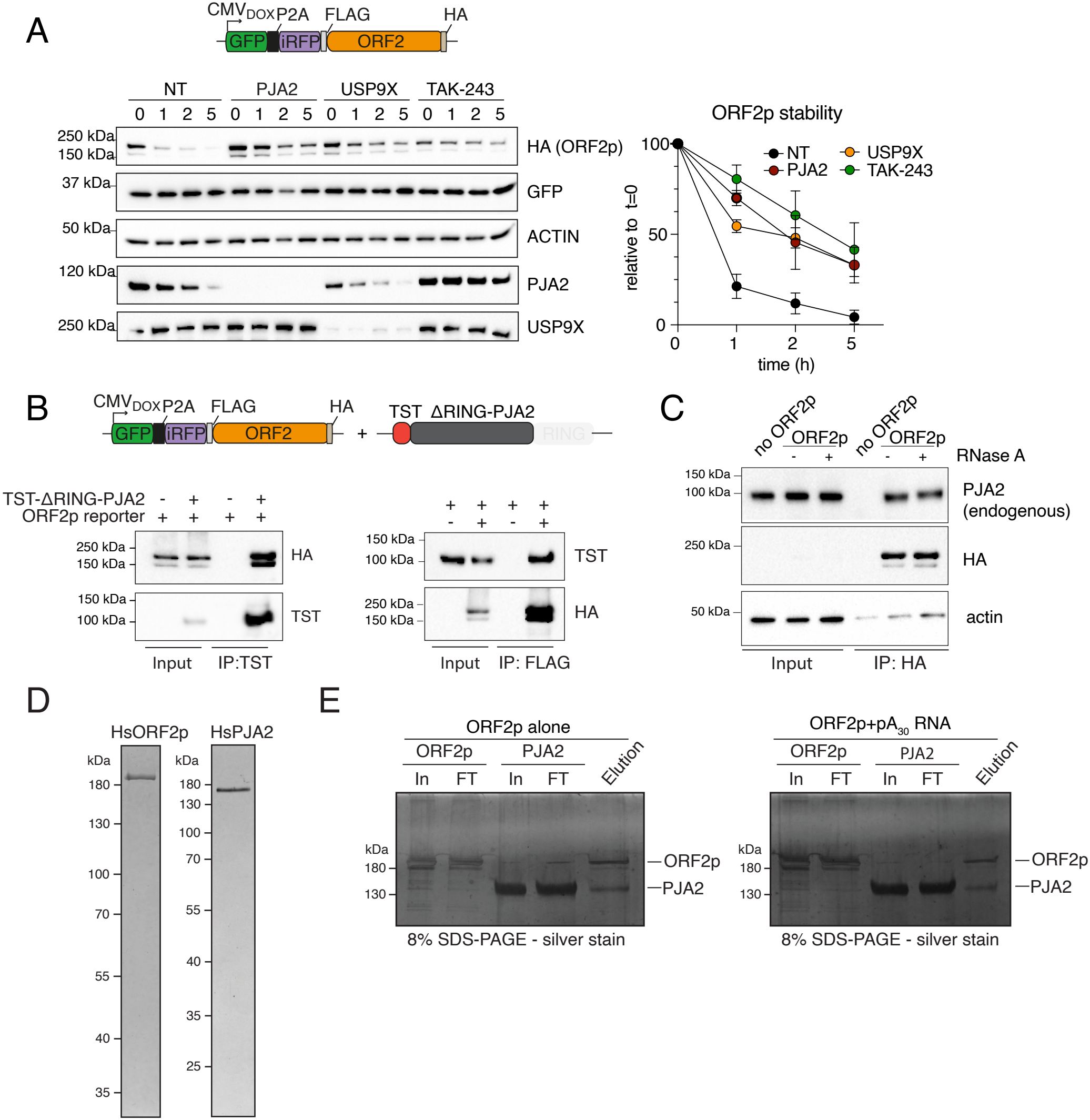
Validation of the PJA2–ORF2p interaction. **(A)** Left: cycloheximide chase in HEK293T CRISPR/Cas9 populations (non-targeting, PJA2 KO or USP9X KO) stably expressing GFP-P2A-iRFP-ORF2p, with TAK-243 included to block ubiquitination globally. Blots were probed for HA (ORF2p), GFP, PJA2, USP9X and actin. Right: quantification of ORF2p levels normalised to actin and to initial ORF2p levels. Data are mean from n=2 biological replicates. **(B)** Reciprocal co-immunoprecipitation between Twin-Strep-tagged ΔRING PJA2 and FLAG/HA-tagged ORF2p expressed from the GFP-P2A-iRFP in PJA2 KO HEK293T cells. Left: Strep-Tactin pulldown probed for HA and Twin-Strep tag. Right: anti-FLAG immunoprecipitation probed for Twin-Strep-tagged PJA2 and HA. **(C)** Anti-HA immunoprecipitation from HEK293T cells expressing the GFP-P2A-iRFP-ORF2p-HA reporter, probed for endogenous PJA2 and HA. Cleared lysates were incubated for 10 min at 30 °C with or without 100 µg/ml RNase A before immunoprecipitation. RNase treatment reduced recoverable RNA by 87%. **(D)** Coomassie-stained SDS-PAGE of purified human ORF2p and PJA2. **(E)** Silver-stained SDS-PAGE gel of ORF2p-pulldown assays. Purified PJA2 was incubated with beads pre-bound to either ORF2p (left) or ORF2p bound to a 30 nt poly(A) RNA.

**Fig. S5:**
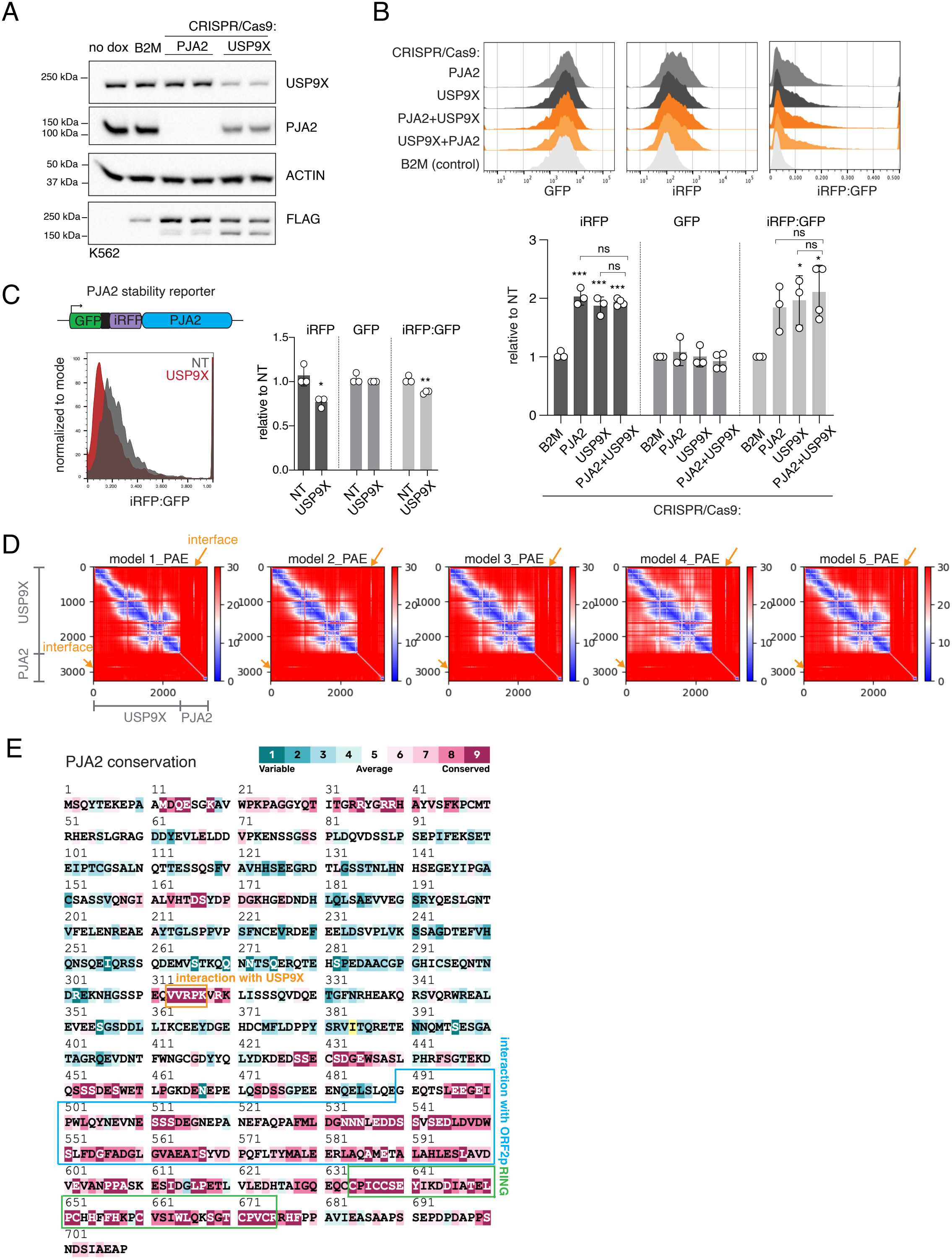
Characterization of the USP9X–PJA2 relationship. **(A)** Western blot of PJA2, USP9X and ORF2p in K562 CRISPR/Cas9 populations with B2M (control), PJA2- or USP9X-targeting sgRNAs, expressing the GFP-P2A-iRFP-FLAG-ORF2p-HA reporter and induced with doxycycline for 16 h. **(B)** Top: flow cytometry histograms of GFP, iRFP and the iRFP/GFP ratio for the GFP-P2A-iRFP-ORF2p reporter in K562 cells, induced with doxycycline for 16 h. PJA2 or USP9X CRISPR/Cas9 populations were subsequently transduced with USP9X- or PJA2-targeting sgRNAs to generate double knockouts. Bottom: quantification of GFP and iRFP gMFI and the iRFP/GFP ratio, relative to non-targeting control. Double knockouts generated in either order (PJA2 then USP9X, or USP9X then PJA2) are pooled as PJA2+USP9X in the quantification. One-way ANOVA with Tukey’s multiple comparisons test, adjusted p value: iRFP, PJA2 vs. control <0.0001, USP9X vs. B2M <0.0001, PJA2+USP9X vs. B2M, <0.0001. iRFP/GFP, USP9X vs. B2M 0.0494, PJA2+USP9X vs B2M 0.0167. All other comparisons are not significant. n=3-4 (independent sgRNAs). **(C)** Flow cytometry histograms of the iRFP/GFP ratio for the GFP-P2A-iRFP-PJA2 reporter in HEK293T CRISPR/Cas9 populations with non-targeting or USP9X-targeting sgRNAs, induced with doxycycline for 16 h. Right: quantification relative to non-targeting control. Data are mean ± SD from n = 3 biological replicates. Unpaired two-tailed t-test for each parameter: iRFP: p-value =0.0158, iRFP/GFP: p-value=0.048 **(D)** Predicted aligned error (PAE) plots for five AlphaFold models of the USP9X–PJA2 complex. Residues 1–2570 correspond to USP9X and 2571–3278 to PJA2. **(E)** Conservation of full-length PJA2, coloured from variable (teal) to conserved (magenta) according to the ConSurf scale. The VRP motif at the predicted USP9X interface is boxed in orange, the ORF2p-binding region (490-600) in blue, and the RING domain in green.

**Fig. S6:**
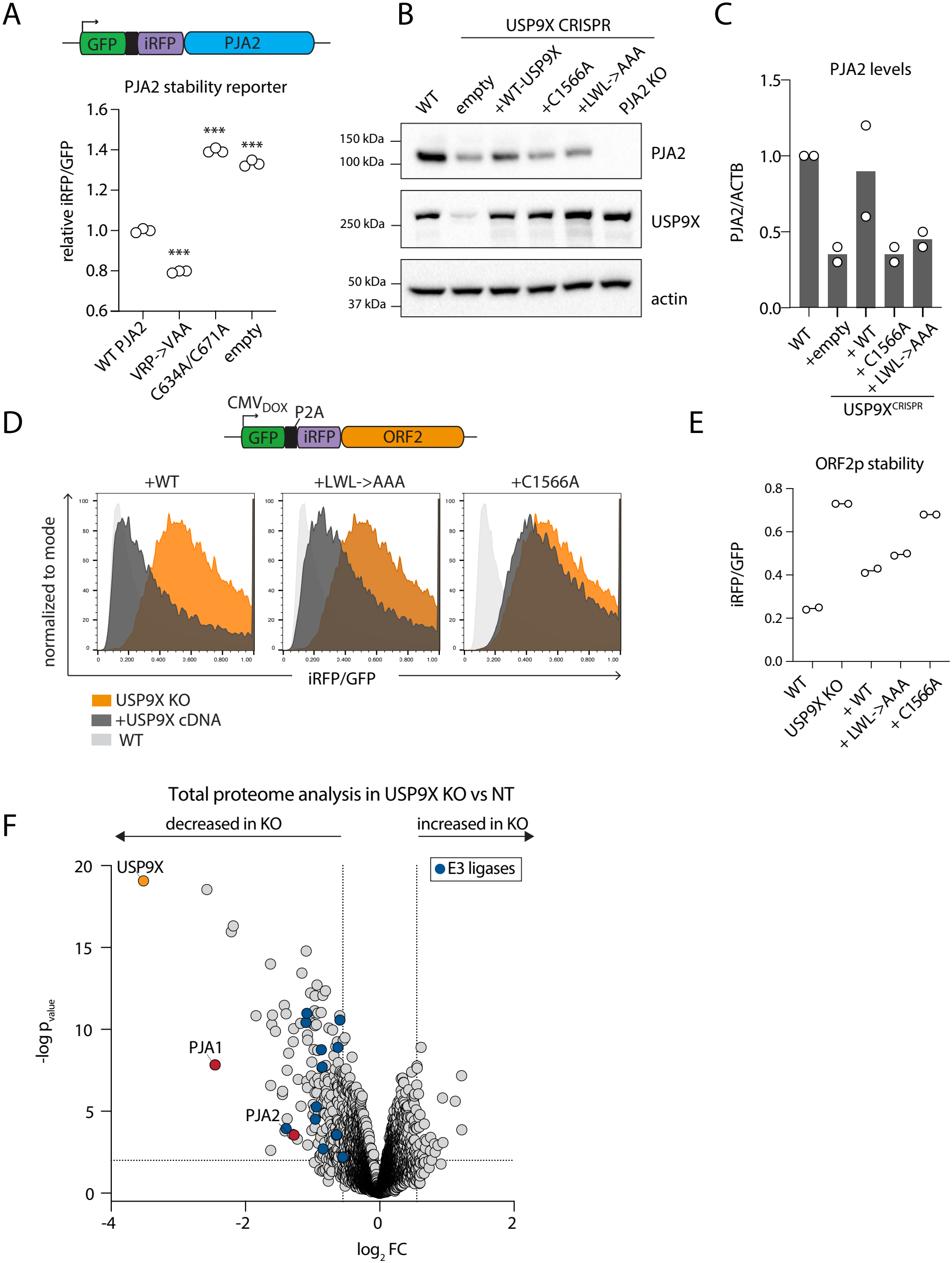
USP9X catalytic activity and PJA2 binding in ORF2p regulation. **(A)** Quantification of iRFP/GFP ratio in HEK293T cells expressing the reporter with wild-type PJA2, the USP9X-interface mutant (VRP→VAA), the catalytically inactive mutant (C634A/C671A), or no insert, relative to wild-type PJA2. Data are mean ± from n=3 biological replicates. One-way ANOVA with Dunnett’s multiple comparisons test against WT-PJA2, adjusted p value: empty <0.0001, VRP→VAA <0.0001, C634A/C671A <0.0001. **(B)** Western blot of HEK293T cells USP9X CRISPR/Cas9 populations reconstituted with empty vector, wild-type USP9X, catalytically inactive USP9X (C1566A) or the PJA2-interface mutant (LWL→AAA), and PJA2 KO cells. **(C)** Quantification of PJA2 levels from (B), normalized to actin and to non-targeting control. n=2 biological replicates. **(D)** Flow cytometry histograms of the iRFP/GFP ratio in wild-type HEK293T cells, USP9X KO cells, and USP9X KO cells reconstituted with wild-type USP9X, the PJA2-interface mutant (LWL→AAA) or catalytically inactive USP9X (C1566A), induced with doxycycline for 14 h. **(E)** Quantification of the iRFP/GFP ratio from D. Data are mean from n=2 technical replicates. **(F)** Volcano plot of total proteome changes in USP9X KO relative to non-targeting (NT) HEK293T cells. E3 ubiquitin ligases are highlighted in blue; USP9X, PJA1 and PJA2 are labelled. Dotted lines indicate significance thresholds (adj p<0.01, |log_2_fold change|>0.58). Data are from n=3 biological replicates (independent populations).

**Fig. S7:**
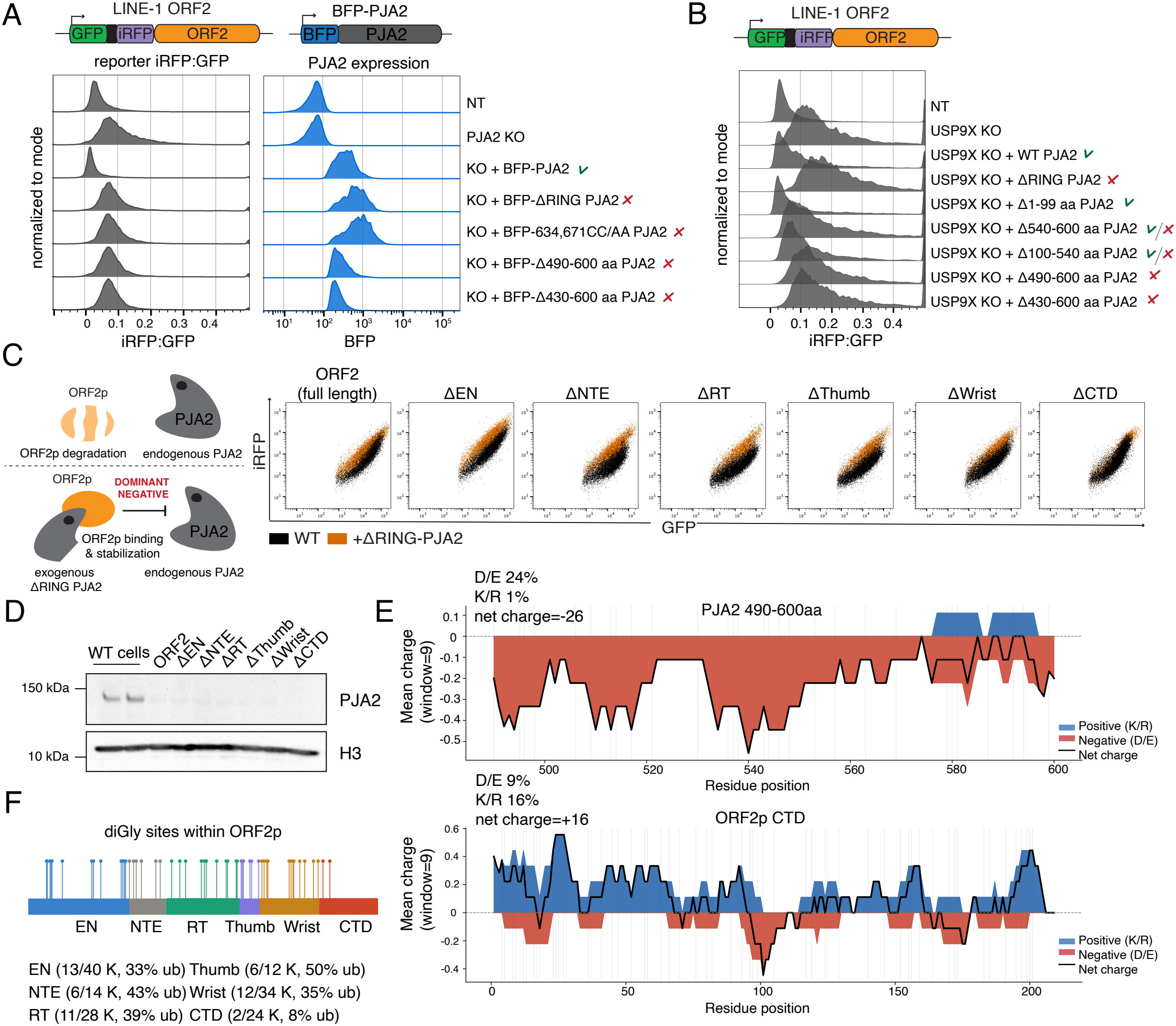
Regions of PJA2 and ORF2p required for their interaction. **(A)** Left: Flow cytometry histograms of the iRFP/GFP ratio in HEK293T non-targeting or PJA2 KO populations reconstituted with BFP-tagged wild-type PJA2, ΔRING PJA2, catalytically inactive PJA2 (C634A/C671A), or the Δ490–600 or Δ430–600 deletion mutants, induced with doxycycline for 16 h. Analysis was restricted to BFP-positive cells. Right: BFP fluorescence confirming expression of each construct. Ticks and crosses indicate rescue of the iRFP/GFP ratio. **(B)** Flow cytometry histograms of the iRFP/GFP ratio in HEK293T non-targeting or USP9X KO populations reconstituted with the indicated PJA2 constructs as in Fig. 3B. **(C)** Left: schematic of the dominant-negative approach, in which ΔRING PJA2 binds ORF2p but cannot ubiquitinate it, stabilizing ORF2p. Right: flow cytometry dot plots of GFP versus iRFP fluorescence in HEK293T cells expressing full-length ORF2p or the indicated domain deletion mutants, without (black) or with (orange) ΔRING PJA2, induced with doxycycline for 16 h. **(D)** Western blot of PJA2 in wild-type HEK293T cells and cells expressing the indicated ORF2p domain deletion mutants, with histone H3 as a loading control. **(E)** Charge distribution across the PJA2 490–600 region (top) and the ORF2p C-terminal domain (bottom). Mean charge was calculated over a sliding window; positive (K/R) and negative (D/E) residues are shown in blue and red, respectively, with net charge indicated. **(F)** Distribution of diGly(K-ε−gg) sites across ORF2p domains from the diGly proteomics in PJA2 KO cells. The number of modified lysines relative to the total in each domain is indicated.

**Fig. S8:**
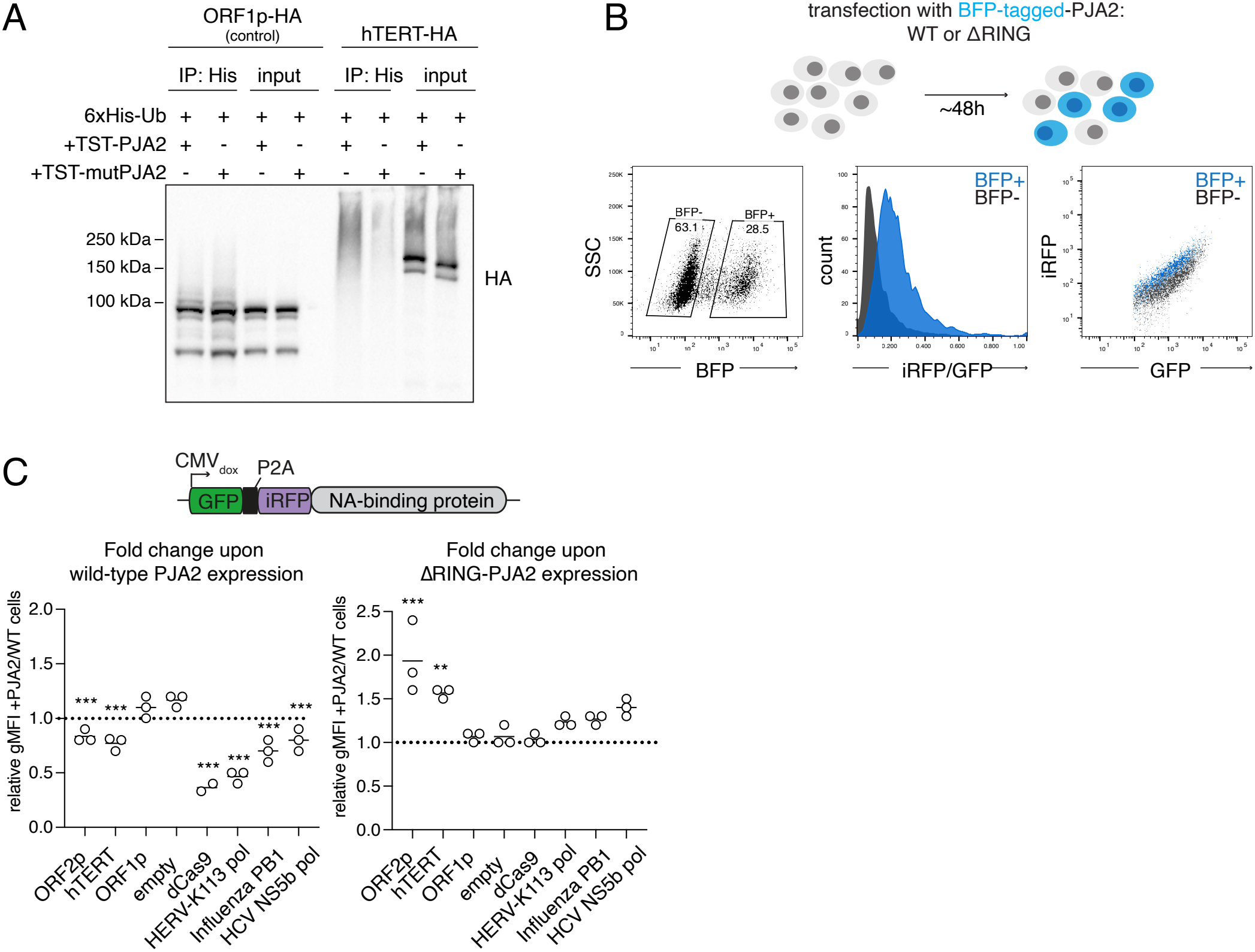
Sensitivity of TERT and other nucleic acid-binding proteins to PJA2. **(A)** His-ubiquitin pulldown from HEK293T cells co-expressing 6xHis-ubiquitin, HA-tagged ORF1p (control) or HA-tagged TERT, and Twin-Strep-tagged wild-type or catalytically inactive C634A,C671A PJA2 (mutPJA2). Ubiquitin conjugates were purified on Ni-NTA under denaturing conditions and probed for HA; inputs are shown. **(B)** Schematic of the ‘one-pot’ experiment: cells were transfected with BFP-tagged wild-type or ΔRING PJA2 and the mixed population was analyzed 48 h later. Cells were gated based on BFP signal and analyzed for their iRFP/GFP ratio. **(C)** Quantification of relative substrate levels upon expression of wild-type PJA2 (left) or ΔRING PJA2 (right), for the indicated proteins expressed from the GFP-P2A-iRFP reporter, induced for 14 h with dox. Values are the iRFP/GFP ratio in BFP-positive relative to BFP-negative cells within the same sample. Data are from n=3 biological replicates, except dCas9 where n=2. One-way ANOVA with Dunnett’s multiple comparisons test against empty construct, adjusted p value: WT-PJA2: ORF2p 0.0006, hTERT <0.0001, dCas9 <0.0001, HERV-K113 pol <0.0001, Influenza PB1 <0.0001, HCV NS5b pol 0.0002, ΔRING-PJA2: ORF2p <0.0001 hTERT 0.0096.

**Fig. S9:**
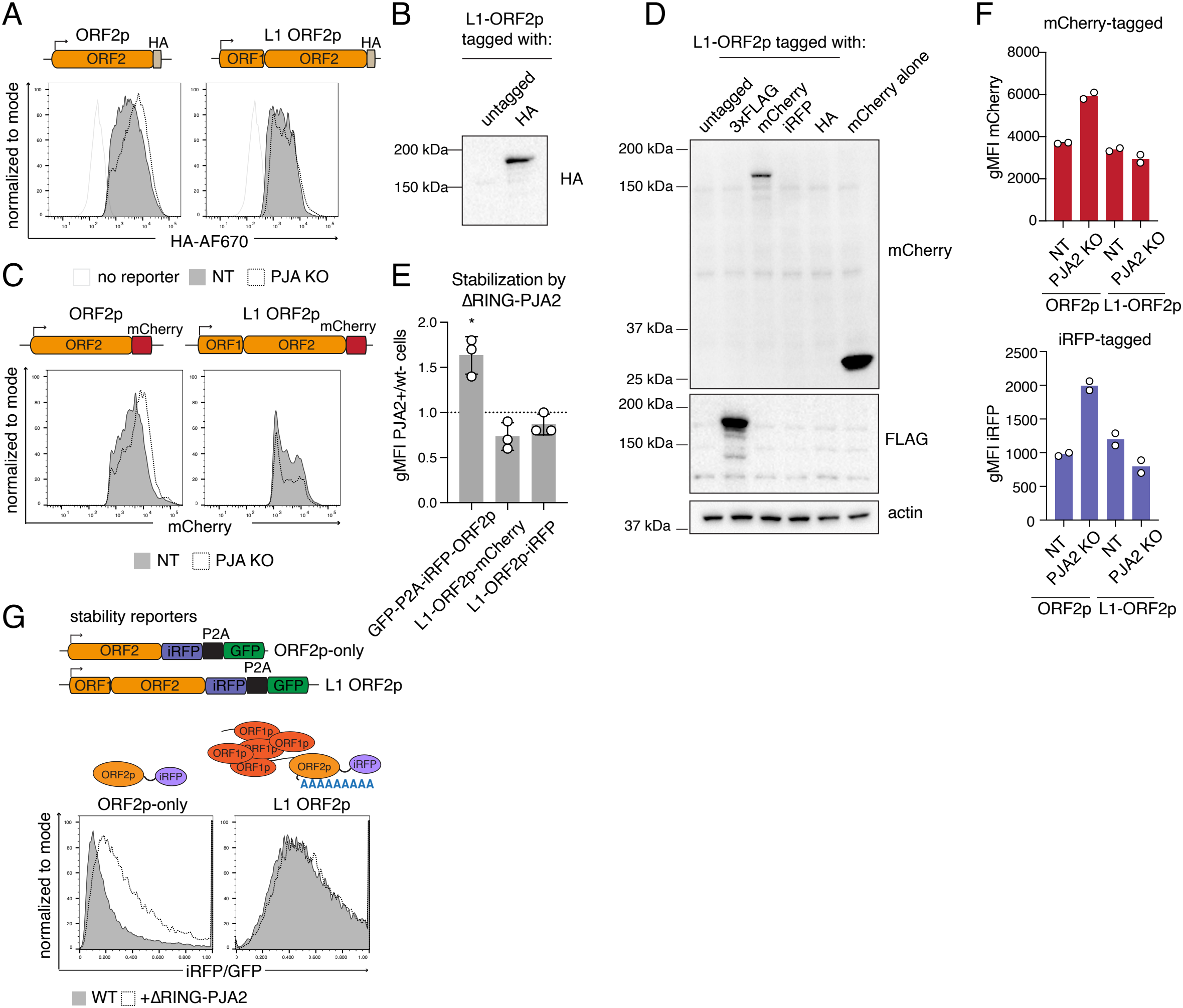
ORF2p sensitivity to PJA2 across tagging strategies and reporter designs **(A)** Flow cytometry histograms of intracellular HA staining (Alexa Fluor-647) in HEK293T non-targeting or PJA2 KO populations expressing HA-tagged ORF2p-only or L1-ORF2p, induced with doxycycline for 16 h. **(B)** Western blot confirming HA tagging of the L1-ORF2p construct in HEK293T. **(C)** Flow cytometry histograms of mCherry fluorescence in HEK293T non-targeting or PJA2 KO populations expressing mCherry-tagged ORF2p-only (left) or L1-ORF2p, induced with doxycycline for 16 h. **(D)** Western blot of L1-ORF2p tagged with 3xFLAG, mCherry, iRFP or HA, or mCherry expressed alone, in HEK293T cells, confirming that mCherry-tagged ORF2p migrate at the expected size for the full-length fusion. Blots were probed for mCherry, FLAG and actin. **(E)** Quantification of ORF2p stabilization upon ΔRING-PJA2 expression, shown as the ratio of gMFI in PJA2-expressing to non-expressing cells, for the indicated reporters induced with doxycycline for 16 h. Data are n=3 biological replicates. Deviation from expected no change was tested by two-tailed one-sample t-test against a hypothetical mean of 1 (p-value GFP-P2A-iRFP-ORF2p 0.034). **(F)** Quantification of mCherry (top) and iRFP (bottom) gMFI in HEK293T non-targeting or PJA2 KO populations expressing monocistronic (ORF2p) or bicistronic (L1-ORF2p) constructs, induced with doxycycline for 14 h. Data are n=2 biological replicates. **(G)** Schematics of the monocistronic and bicistronic ORF2p-iRFP-P2A-GFP stability reporters, illustrating free ORF2p and ORF2p assembled with ORF1p and L1 RNA into the L1 RNP. Bottom: flow cytometry histograms of the iRFP/GFP ratio in HEK293T cells without (grey) or with (black outline) ΔRING-PJA2 expression, induced with doxycycline for 16 h.

**Fig. S10:**
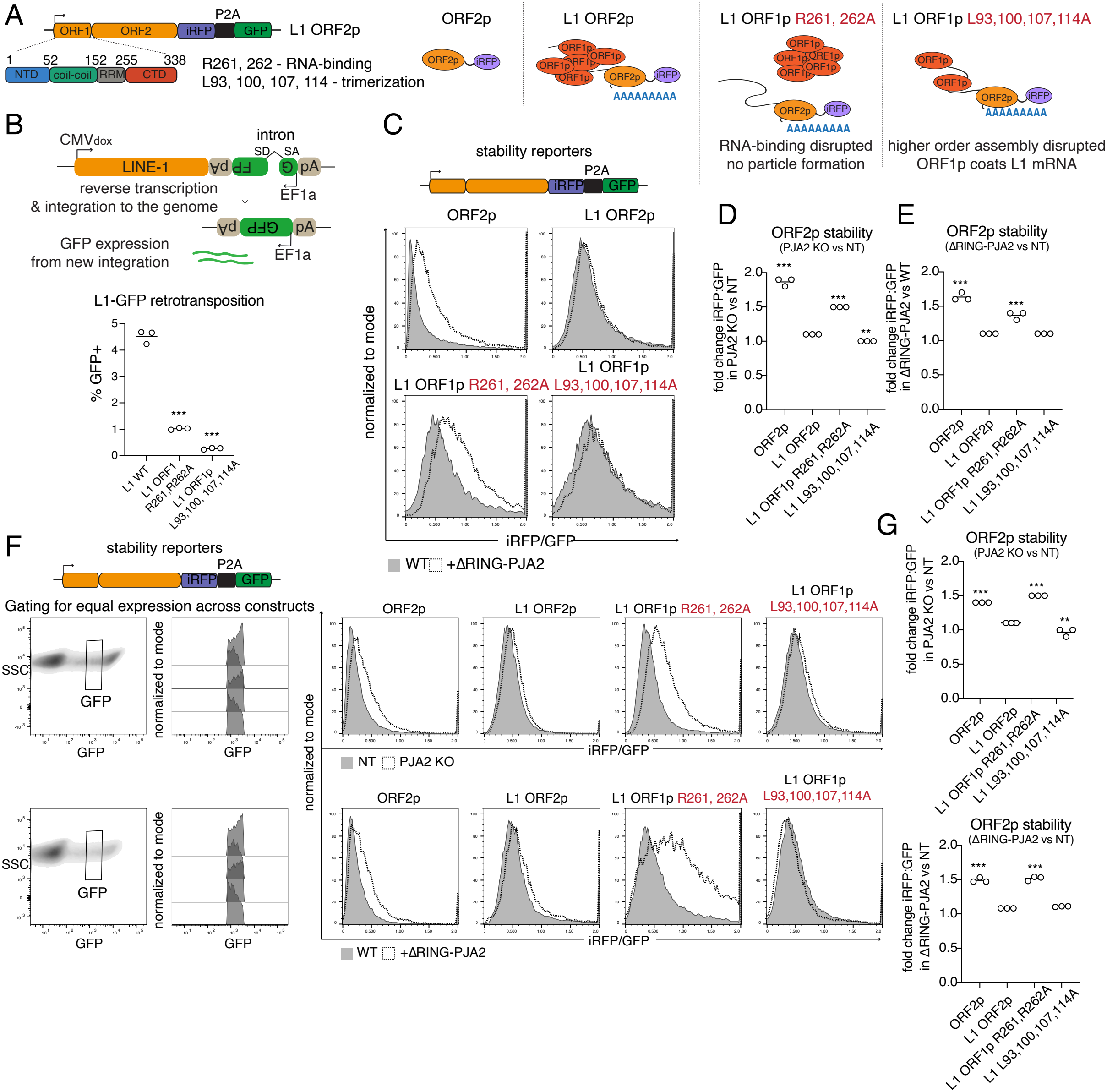
ORF2p sensitivity to PJA2 in the context of ORF1p mutants. **(A)** Left: Schematic of the constructs used: monocistronic ORF2p, bicistronic L1 (L1 ORF2p), and bicistronic L1 carrying the ORF1p RNA-binding mutant R261A/R262A or the leucine-zipper mutant L93A/L100A/L107A/L114A. Positions of the mutations within the ORF1p coiled-coil and CTD are indicated. Right: predicted assembly states of ORF2p for each construct. **(B)** Top: schematic of the L1-GFP retrotransposition assay, in which GFP is expressed only following splicing, reverse transcription and integration of the reporter. Bottom: retrotransposition of wild-type L1 and the indicated ORF1p mutants in HEK293T cells, measured as the percentage of GFP-positive cells 5 days after doxycycline induction. Data are mean from n=3 biological replicates. One-way ANOVA with Dunnett’s multiple comparisons test against L1 WT, adjusted p value: <0.0001 L1 R261A R262A, 0.0001 L1 L93, 100, 107, 114A. **(C)** Flow cytometry histograms of the iRFP/GFP ratio for the ORF2p-iRFP-P2A-GFP stability reporters, from a one-pot assay in which PJA2 KO cells were co-cultured with BFP-marked non-targeting cells in HEK293T, induced with doxycycline for 14 h. **(D)** Quantification of ORF2p stability as the fold change in iRFP/GFP ratio between PJA2 KO and BFP-marked non-targeting cells co-cultured in the same well, for the indicated constructs. Data are mean from n=3 biological replicates. One-way ANOVA with Dunnett’s multiple comparisons test against L1 WT, adjusted p value: ORF2p <0.0001, <0.0001 L1 R261A R262A, 0.0085 L1 L93, 100, 107, 114A. **(E)** As in (D), for ΔRING-PJA2-expressing relative to wild-type cells. One-way ANOVA with Dunnett’s multiple comparisons test against L1 WT, adjusted p value: ORF2p <0.0001, 0.0001 L1 R261A R262A. **(F)** Left: gating strategy restricting analysis to cells with equal GFP expression across constructs. Right: flow cytometry histograms of the iRFP/GFP ratio within the GFP-matched gate, for the experiments shown in (D) and (E). **(G)** Quantification of the GFP-matched analysis in (F), shown as in (D) (top) and (E) (bottom). Data are mean from n=3 biological replicates. One-way ANOVA with Dunnett’s multiple comparisons test against L1 WT, adjusted p value for D: ORF2p <0.0001, <0.0001 L1 R261A R262A, 0.012 L1 L93, 100, 107, 114A; for E: ORF2p <0.0001, <0.0001 L1 R261A R262A.

**Fig. S11:**
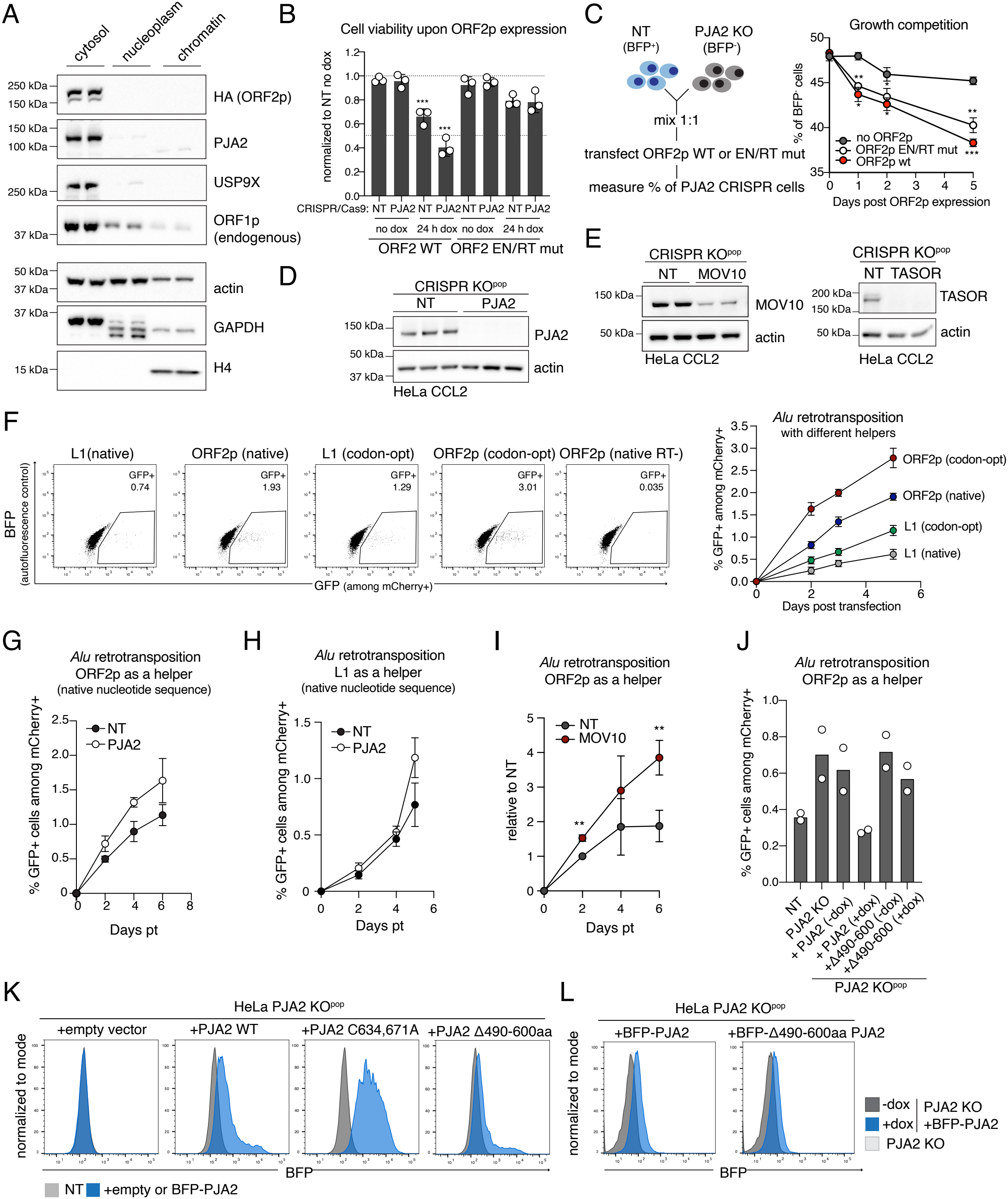
ORF2p toxicity and *Alu* retrotransposition upon loss of PJA2. **(A)** Western blot of cytosolic, nucleoplasmic and chromatin fractions from HEK293T cells expressing HA-tagged ORF2p from GFP-P2A-iRFP reporter, probed for ORF2p (HA), PJA2, USP9X and endogenous ORF1p. Actin, GAPDH and histone H4 serve as fractionation controls. **(B)** Cell viability measured by CellTiter-Glo in HEK293T non-targeting or PJA2 KO populations, with or without 24 h induction of wild-type or EN/RT mutant ORF2p. Values are normalized to uninduced non-targeting cells. Data are mean ± SD from n=3 independent experiments. One-way ANOVA with Dunnett’s multiple comparisons test against NT no dox, adjusted p value: 0.0005 NT dox, <0.0001 PJA2 dox. **(C)** Top: schematic of the growth competition assay. BFP-marked non-targeting cells were mixed 1:1 with PJA2 KO cells, transfected with wild-type or EN/RT mutant ORF2p, and the proportion of each population followed over time. Bottom: percentage of BFP-negative (PJA2 KO) cells over 5 days of ORF2p expression. Data are mean ± SD from 3 biological replicates. Statistical significance was assessed by two-way repeated-measures ANOVA with Geisser-Greenhouse correction (effect of genotype, P<0.0001; effect of time, P<0.0001; interaction, P<0.0001) and Tukey’s multiple comparisons test (n=3 biological replicates). Adjusted P values versus no ORF2p: ORF2p wt, P = 0.0151 (day 1), 0.0109 (day 2) and 0.0001 (day 5); ORF2p EN/RT mut, P = 0.0005 (day 1), 0.0498 (day 2) and 0.0056 (day 5). **(D)** Western blot confirming PJA2 depletion in HeLa-CCL2 non-targeting and PJA2 CRISPR/Cas9 knockout populations, with actin as a loading control. **(E)** Western blots confirming MOV10 (left) and TASOR (right) depletion in HeLa-CCL2 CRISPR/Cas9 knockout populations, with actin as a loading control. **(F)** *Alu* retrotransposition assay in wild-type HeLa-CCL2. *Alu* and the indicated helper were expressed from a single plasmid, with *Alu* mobilized by full-length L1 or ORF2p of native or codon-optimized sequence, or by a reverse transcriptase-dead D702A ORF2p (RT−) control. Left: representative flow cytometry plots showing GFP-positive cells among mCherry-positive cells 5 days post-transfection. Percentages indicate GFP-positive cells within the gate shown. Right: quantification over time for each helper. Data are mean ± SD from 3 technical replicates. **(G)** *Alu* retrotransposition with ORF2p (native coding nucleotide sequence, including 5’UTR) supplied as helper in HeLa-CCL2 non-targeting or PJA2 KO populations, measured as the percentage of GFP-positive cells among mCherry-positive cells at 2, 4 and 6 days post-transfection. Statistical significance was assessed by two-way repeated-measures ANOVA with Geisser-Greenhouse correction (effect of genotype, P = 0.0095; interaction, P = 0.3802). Šidák’s multiple comparisons test at individual timepoints did not reach significance. Data are mean ± SD from 3 technical replicates. Experiment was repeated once with similar results. **(H)** *Alu* retrotransposition with L1 (native nucleotide sequence, including 5’UTR) supplied as helper in HeLa-CCL2 non-targeting or PJA2 KO populations, measured as the percentage of GFP-positive cells among mCherry-positive cells at 2, 3 and 5 days post-transfection. Statistical significance was assessed by two-way repeated-measures ANOVA with Geisser-Greenhouse correction (effect of genotype, P=0.0039; interaction, P=0.0520) with Šidák’s multiple comparisons test. Data are mean ± SD from n=4 technical replicates. **(I)** *Alu* retrotransposition with ORF2p (codon-optimized nucleotide sequence) supplied as helper in HeLa-CCL2 non-targeting or MOV10 KO populations, measured as the percentage of GFP-positive cells among mCherry-positive cells at 2, 4 and 6 days post-transfection and normalized to NT day 2. Data are mean ± SD from 2 independent experiments, each with 2 independent polyclonal KO populations. Statistical significance was assessed by two-way repeated-measures ANOVA (effect of genotype, P=0.0076; interaction, P=0.0695) with Šidák’s multiple comparisons test. Adjusted P values for NT versus MOV10: P = 0.0049 (day 2), 0.4030 (day 4) and 0.0035 (day 6). **(J)** *Alu* retrotransposition with ORF2p (codon-optimized nucleotide sequence) as helper in HeLa-CCL2 non-targeting or PJA2 KO populations stably expressing doxycycline-inducible BFP-tagged wild-type PJA2 or PJA2 Δ490–600, with or without doxycycline induction measured 3 days after reporter transfection. Data are from n=2 technical replicates. **(K)** Flow cytometry histograms of BFP fluorescence in HeLa PJA2 CRISPR/Cas9 knockout populations reconstituted with BFP-tagged wild-type PJA2, catalytically inactive PJA2 (C634A/C671A) or PJA2 Δ490–600, or with empty vector. Non-targeting cells shown in grey as a reference for background fluorescence. **(L)** Flow cytometry histograms of BFP fluorescence in HeLa PJA2 KO populations stably expressing doxycycline-inducible BFP-tagged wild-type PJA2 (left) or PJA2 Δ490–600 (right), with or without doxycycline induction. Parental PJA2 KO cells are shown in light grey.

**Fig. S12:**
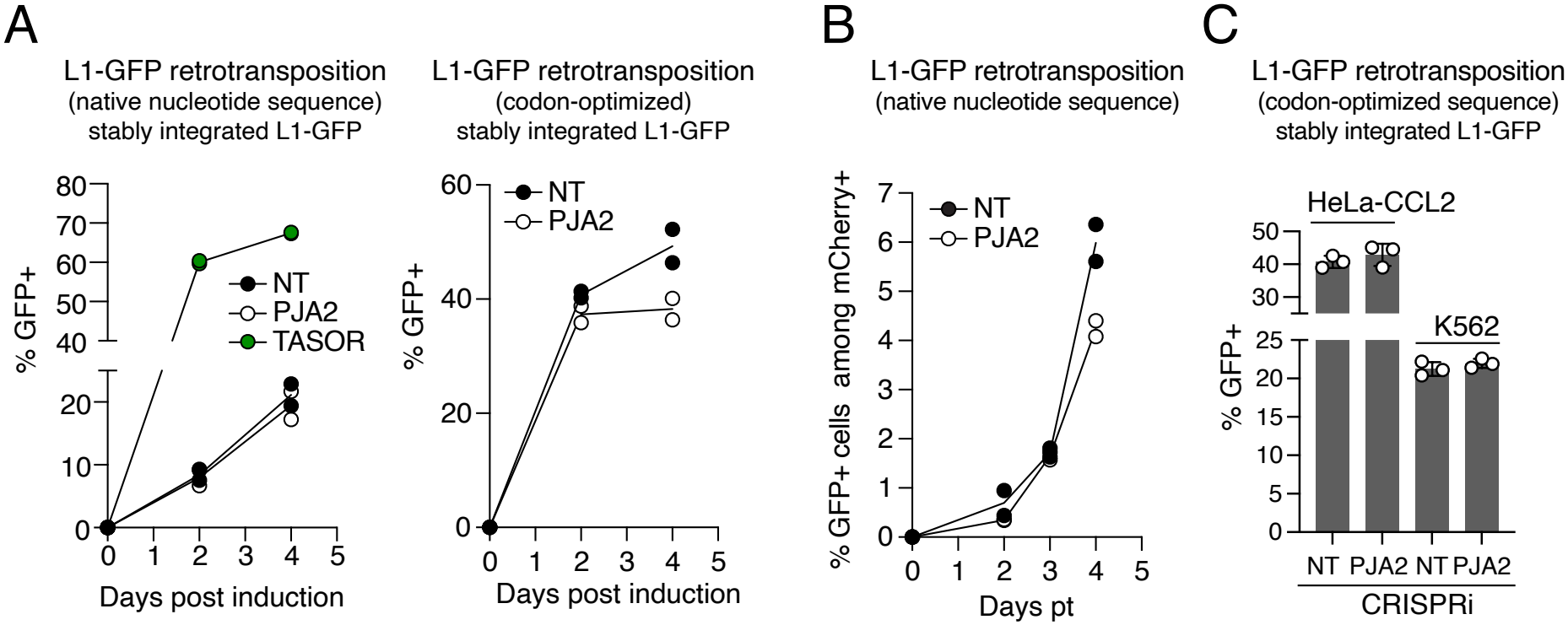
PJA2 depletion does not affect L1 retrotransposition across sequence contexts, expression systems and cell lines. **(A)** L1 retrotransposition in HeLa-CCL2 cells stably expressing an L1-GFP reporter with the native (left) or codon-optimized (right) L1 nucleotide sequence, upon non-targeting, PJA2- or TASOR-targeting CRISPR/Cas9, measured as the percentage of GFP-positive cells at 2 and 4 days after doxycycline induction. TASOR KO was used as a positive control only for the native reporter, as the codon-optimized reporter is insensitive to HUSH depletion. Points represent two independent sgRNAs per condition. **(B)** L1 retrotransposition in HeLa-CCL2 non-targeting or PJA2 KO populations transiently transfected with an L1-GFP reporter of native nucleotide sequence, measured as the percentage of GFP-positive cells among mCherry-positive cells at 2, 3 and 4 days post-transfection. Non-targeting and PJA2 KO cells were co-cultured in the same well and distinguished by BFP expression in non-targeting populations. Points represent individual populations (n=2). **(C)** L1 retrotransposition in HeLa-CCL2 and K562 cells stably expressing a codon-optimized L1-GFP reporter, following CRISPRi with non-targeting or PJA2-targeting sgRNAs. Bars represent the mean and points individual populations, each generated with a different PJA2-targeting sgRNA (n = 3).

