## Supplementary Tables S1-3 for "Selective degradation restricts LINE-1 reverse transcriptase activity"

### Table S1. Plasmids used in this study.

| No. | Internal number | Name | Plasmid description | Delivery | Source | Comments |
|---|---|---|---|---|---|---|
| **General plasmids** | | | | | | |
| 1 | 199 | psPAX2 | packaging plasmid for lentivirus | packaging | Paul Lehner lab (Cambridge) | |
| 2 | 977 | pMD2.G | packaging plasmid for lentivirus | packaging | Paul Lehner lab (Cambridge) | |
| 3 | pB | piggyBac-transposase | piggyBac transposase for integration | transient | Stanford | |
| 4 | 1844 | pHRSIN.pSFFV FLAG-NLS-Cas9-NLS pGK Hygro | Cas9 expression vector | lentiviral | Paul Lehner lab (Cambridge) | |
| 5 | 2672 | pSpCas9(BB)-2A-Puro (PX459) V2.0 | all in one CRISPR vector - transient transfection (Cas9+sgRNA) | transient | Addgene (#62988) | |
| 6 | 1862 | pKLV-U6-esgRNA(modifiedBbsI)-PGK-Puro-2A-BFP | lenti for sgRNA expression | lentiviral | Paul Lehner lab (Cambridge) | |
| 7 | pMS164 | pLV hU6-sgRNA hUbC-dCas9-KRAB-T2a-mCherry | all-in-one CRISPRi plasmid (dCas+sgRNA)-mCherry | lentiviral | Seczynska et al. | modified Addgene #71237 (mCherry cloned in place of GFP) |
| 8 | MinCas9 library | pKLV2-U6gRNA(BbsI)-ccdB-pGKpuro2ABFP-W | Garnett Lab MinLibCas9 genome-wide library | lentiviral | Addgene (#164896) | |
| **ORF2p/L1 reporters and controls** | | | | | | |
| 9 | pMS312 | pHRSIN-SFFV-ORF1p-GFP-pGK-Puro | ORF1p-GFP fusion expression plasmid | lentiviral | Seczynska et al. | |
| 10 | pMS314 | pHRSIN-SFFV-ORF2p-GFP-pGK-Puro (codon-optimized sequence) | ORF2p-GFP fusion expression plasmid | lentiviral | Seczynska et al. | |
| 11 | pMS49 | pB-CMVdox-GFP-P2A-iRFP-D205A-ORF2-HA-pUbC-rtTA3-IRES-Blast | stability ORF2p reporter with native nucleotide sequence-EN mutant | piggyBac transposon | Seczynska et al. | |
| 12 | pMS50 | pB-CMVdox-GFP-P2A-iRFP-ORF2-HA-pUbC-rtTA3-IRES-Blast | stability ORF2p reporter with native nucleotide sequence-WT | piggyBac transposon | Seczynska et al. | |
| 13 | pMS51 | pB-CMVdox-GFP-P2A-iRFP-D205A-D702A-ORF2-HA-pUbC-rtTA3-IRES-Blast | stability ORF2p reporter with native nucleotide sequence-EN/RT mutant | piggyBac transposon | Seczynska et al. | |
| 14 | pMS52 | pB-CMVdox-GFP-P2A-iRFP-D702A-ORF2-HA-pUbC-rtTA3-IRES-Blast | stability ORF2p reporter with native nucleotide sequence-RT mutant | piggyBac transposon | Seczynska et al. | |
| 15 | pMS53 | pB-CMVdox-GFP-P2A-iRFP-ORF1p-HA-pUbC-rtTA3-IRES-Blast | stability ORF1p control reporter | piggyBac transposon | Seczynska et al. | |
| 16 | pMS51-FLAG | pB-CMVdox-GFP-P2A-iRFP-FLAG-ORF2-HA-pUbC-rtTA3-IRES-Blast | stability ORF2p reporter with native nucleotide sequence-EN/RT mutant with FLAG tag | piggyBac transposon | Seczynska et al. | |
| 17 | pMS236 | pB-CMVdox-GFP-IRES-FLAG-iRFP-ORF2p-EN/RT-HA-UbC-Blast | stability ORF2p reporter with codon-optimized sequence-EN/RT mutant with IRES | piggyBac transposon | Seczynska et al. | |
| 18 | pMS234 | pB-CMVdox-GFP-IRES-FLAG-iRFP-no insert-UbC-Blast | stability ORF1p control reporter with IRES | piggyBac transposon | Seczynska et al. | |
| 19 | pMH5 | pB-CMVdox-GFP-P2A-iRFP-D205A-ORF2-HA-pUbC-rtTA3-IRES-Blast | stability ORF2p reporter with codon-optimized sequence-EN mutant | piggyBac transposon | Seczynska et al. | |

| No. | Internal number | Name | Plasmid description | Delivery | Source | Comments |
|---|---|---|---|---|---|---|
| 20 | pMS257 | pB-CMVdox-ORF2 (untagged) pUbC-rtTA3-IRES-Blast | ORF2p expression plasmid (codon-optimized sequence) | piggyBac transposon | Seczynska et al. | |
| 21 | pMS258 | pB-CMVdox-D205A, D702A-ORF2 (untagged) pUbC-rtTA3-IRES-Blast | ORF2p expression plasmid (codon-optimized sequence)-EN/RT mutant | piggyBac transposon | Seczynska et al. | |
| 22 | pMS205 | pB-CMVdox-GFP-P2A-iRFP-ΔEN-ORF2-HA-pUbC-rtTA3-IRES-Blast | stability ORF2p reporter with codon-optimized sequence-ΔEN | piggyBac transposon | Seczynska et al. | |
| 23 | pMS191 | pB-CMVdox-GFP-P2A-iRFP-ΔEN-linker-ORF2-HA-pUbC-rtTA3-IRES-Blast | stability ORF2p reporter with codon-optimized sequence-ΔEN-linker | piggyBac transposon | Seczynska et al. | |
| 24 | pMS192 | pB-CMVdox-GFP-P2A-iRFP-ΔNTE-ORF2-HA-pUbC-rtTA3-IRES-Blast | stability ORF2p reporter with codon-optimized sequence-ΔNTE | piggyBac transposon | Seczynska et al. | |
| 25 | pMS193 | pB-CMVdox-GFP-P2A-iRFP-ΔRT-ORF2-HA-pUbC-rtTA3-IRES-Blast | stability ORF2p reporter with codon-optimized sequence-ΔRT | piggyBac transposon | Seczynska et al. | |
| 26 | pMS194 | pB-CMVdox-GFP-P2A-iRFP-ΔThumb-ORF2-HA-pUbC-rtTA3-IRES-Blast | stability ORF2p reporter with codon-optimized sequence-Δthumb | piggyBac transposon | Seczynska et al. | |
| 27 | pMS195 | pB-CMVdox-GFP-P2A-iRFP-ΔWrist-ORF2-HA-pUbC-rtTA3-IRES-Blast | stability ORF2p reporter with codon-optimized sequence-ΔWrist | piggyBac transposon | Seczynska et al. | |
| 28 | pMS196 | pB-CMVdox-GFP-P2A-iRFP-ΔCTD-ORF2-HA-pUbC-rtTA3-IRES-Blast | stability ORF2p reporter with codon-optimized sequence-ΔCTD | piggyBac transposon | Seczynska et al. | |
| 29 | pMS259 | pB-CMVdox-ORF2p-mCherry-(codon-optimized)-pEF1a-GFP-intron-cassette-pUbC-rtTA3-IRES-Blast | ORF2p expression plasmid (codon-optimized sequence) - mCherry fusion | piggyBac transposon | Seczynska et al. | |
| 30 | pMS260 | pB-CMVdox-ORF2p-iRFP720-(codon-optimized)-pEF1a-GFP-intron-cassette-pUbC-rtTA3-IRES-Blast | ORF2p expression plasmid (codon-optimized sequence) - iRFP720 fusion | piggyBac transposon | Seczynska et al. | |
| 31 | pMS240 | pB-CMVdox-L1 ORF2p-mCherry-(codon-optimized)-pEF1a-GFP-intron-cassette-pUbC-rtTA3-IRES-Blast | L1 retrotransposition reporter - codon-optimized sequence (ORF2p-mCherry) | piggyBac transposon | Seczynska et al. | |
| 32 | pMS241 | pB-CMVdox-L1 ORF2p-iRFP720-(codon-optimized)-pEF1a-GFP-intron-cassette-pUbC-rtTA3-IRES-Blast | L1 retrotransposition reporter - codon-optimized sequence (ORF2p-iRFP) | piggyBac transposon | Seczynska et al. | |
| 33 | pMS188 | pB-CMVdox-L1 (codon-optimized)-pEF1a-GFP-intron-cassette-pUbC-rtTA3-IRES-Blast | L1 retrotransposition reporter - codon-optimized sequence | piggyBac transposon | Joanna Wysocka lab (Stanford) | |
| 34 | 2933 | pB-CMVdox-L1 (native sequence)-pEF1a-GFP-intron-cassette-pUbC-rtTA3-IRES-Blast | L1 retrotransposition reporter - native nucleotide sequence | piggyBac transposon | Joanna Wysocka lab (Stanford) | |
| 35 | pMS246 | pB-CMVdox-ORF2p-HA-(codon-optimized)-pEF1a-GFP-intron-cassette-pUbC-rtTA3-IRES-Blast | ORF2p expression plasmid (codon-optimized sequence) (ORF2p-HA) | piggyBac transposon | Seczynska et al. | |
| 36 | pMS255 | pB-CMVdox-L1 ORF2p-HA-(codon-optimized)-pEF1a-GFP-intron-cassette-pUbC-rtTA3-IRES-Blast | L1 retrotransposition reporter - codon-optimized sequence (ORF2p-HA) | piggyBac transposon | Seczynska et al. | |
| 37 | pMS299 | pB-CMVdox-L1 R261A R262A mutant ORF2p-HA-(codon-optimized)-pEF1a-GFP-intron-cassette-pUbC-rtTA3-IRES-Blast | L1 retrotransposition reporter - codon-optimized sequence (ORF2p-HA) R261A R262A mutant | piggyBac transposon | Seczynska et al. | |

| No. | Internal number | Name | Plasmid description | Delivery | Source | Comments |
| --- | --- | --- | --- | --- | --- | --- |
| 38 | pMS300 | pB-CMVdox-L1 Leucine Zipper mutant ORF2p-HA (codon-optimized)-pEF1a-GFP-intron-cassette-pUbC-rtTA3-IRES-Blast | L1 retrotransposition reporter - codon-optimized sequence (ORF2p-HA) Leucine Zipper mutant | piggyBac transposon | Seczynska et al. | |
| 39 | pMS285 | pB-CMVdox-ORF2-iRFP-P2A-GFP-pUbC-rtTA3-IRES-Blast | stability ORF2p reporter with codon-optimized sequence (iRFP-P2A-GFP cassette at C-term) | piggyBac transposon | Seczynska et al. | |
| 40 | pMS308 | pB-CMVdox-L1 ORF2p-iRFP-P2A-GFP-(codon-optimized)-pEF1a-GFP-intron-cassette-pUbC-rtTA3-IRES-Blast | stability L1 ORF2p reporter with codon-optimized sequence (iRFP-P2A-GFP cassette at C-term) | piggyBac transposon | Seczynska et al. | |
| 41 | pMS310 | pB-CMVdox-L1 R261A R262A ORF2p-iRFP-P2A-GFP-(codon-optimized)-pEF1a-GFP-intron-cassette-pUbC-rtTA3-IRES-Blast | stability L1 ORF2p reporter with codon-optimized sequence (iRFP-P2A-GFP cassette at C-term) - R261A R262A | piggyBac transposon | Seczynska et al. | |
| 42 | pMS311 | pB-CMVdox-L1 Leucine Zipper mutant ORF2p-iRFP-P2A-GFP-(codon-optimized)-pEF1a-GFP-intron-cassette-pUbC-rtTA3-IRES-Blast | stability L1 ORF2p reporter with codon-optimized sequence (iRFP-P2A-GFP cassette at C-term) - Leucine Zipper mutant | piggyBac transposon | Seczynska et al. | |
| **Alu retrotransposition reporters** | | | | | | |
| 43 | pMS267 | cepB-AluY-EGFP Tet reporter plasmid-CMV-Full-length native L1-ORF2-pHSV-TK-Blast | Alu retrotransposition reporter - L1 helper - native nucleotide sequence | transient; cepB | Seczynska et al. | modified from plasmid pSMA72_pBSAluEFSegfp(427) in: Amano et al. 2026 https://doi.org/10.64898/2026.09.26.754642 |
| 44 | pMS269 | cepB-AluY-EGFP Tet reporter plasmid-CMV-native ORF2-pHSV-TK-Blast | Alu retrotransposition reporter - ORF2p helper - native nucleotide sequence | transient; cepB | Seczynska et al. | |
| 45 | pMS271 | cepB-AluY-EGFP Tet reporter plasmid-CMV-codon-optimized L1-ORF2 (no 5'UTR)-pHSV-TK-Blast | Alu retrotransposition reporter - L1 helper - codon-optimized nucleotide sequence | transient; cepB | Seczynska et al. | |
| 46 | pMS272 | cepB-AluY-EGFP Tet reporter plasmid-CMV-codon-optimized ORF2 (no 5'UTR)-pHSV-TK-Blast | Alu retrotransposition reporter - ORF2p helper - codon-optimized nucleotide sequence | transient; cepB | Seczynska et al. | |
| 47 | pTM549 | cepB-AluY-EGFP Tet reporter plasmid-CMV-ORF2-3XFLAG RT mutant-pHSV-TK-Blast | Alu retrotransposition reporter - ORF2p helper - native nucleotide sequence - RT mutant D702A | transient; cepB | Tomoichiro Miyoshi lab (RIKEN) | Amano et al. 2026 https://doi.org/10.64898/2026.09.26.754642 |
| **DNA/RNA-binding reporter constructs** | | | | | | |
| 48 | pMS183 | pB-CMVdox-GFP-P2A-iRFP-TERT-HA-pUbC-rtTA3-IRES-Blast | stability reporter for TERT | piggyBac transposon | Seczynska et al. | |
| 49 | pMS198 | pB-CMVdox-GFP-P2A-iRFP-FLAG-no insert-HA-pUbC-rtTA3-IRES-Blast | stability no insert control reporter | piggyBac transposon | Seczynska et al. | |
| 50 | pMS199 | pB-CMVdox-GFP-P2A-iRFP-HCV NS5b-HA-pUbC-rtTA3-IRES-Blast | stability reporter for HCV NS5b | piggyBac transposon | Seczynska et al. | |
| 51 | pMS200 | pB-CMVdox-GFP-P2A-iRFP-Influenza PB1-HA-pUbC-rtTA3-IRES-Blast | stability reporter for Influenza PB1 | piggyBac transposon | Seczynska et al. | |
| 52 | pMS201 | pB-CMVdox-GFP-P2A-iRFP-HERV-K113 POL-HA-pUbC-rtTA3-IRES-Blast | stability reporter for HERV-K113 pol | piggyBac transposon | Seczynska et al. | |

| No. | Internal number | Name | Plasmid description | Delivery | Source | Comments |
|---|---|---|---|---|---|---|
| 53 | pMS202 | pB-CMVdox-GFP-P2A-iRFP-dCas9-HA-pUbC-rtTA3-IRES-Blast | stability reporter for dCas9 | piggyBac transposon | Seczynska et al. | |
| **PJA2/USP9X/Ub expression plasmids** | | | | | | |
| 54 | pMS167 | pKLV-pEF1a-TwinStrep-PJA2-pGK-Hygro | expression of Twin-Strep tagged PJA2 | lentiviral | Seczynska et al. | |
| 55 | pMS168 | pKLV-pEF1a-TwinStrep-ΔRING-PJA2-pGK-Hygro | expression of Twin-Strep tagged PJA2 - ΔRING | lentiviral | Seczynska et al. | |
| 56 | pMS172 | pKLV-pEF1a-TwinStrep- Δ1-99+ΔRING-PJA2-pGK-Hygro | expression of Twin-Strep tagged PJA2 - Δ1-99+ΔRING | lentiviral | Seczynska et al. | |
| 57 | pMS173 | pKLV-pEF1a-TwinStrep- Δ540-600+ΔRING-PJA2-pGK-Hygro | expression of Twin-Strep tagged PJA2 - Δ540-600+ΔRING | lentiviral | Seczynska et al. | |
| 58 | pMS181 | pKLV-pEF1a-TwinStrep- Δ430-708aa PJA2-pGK-Hygro | expression of Twin-Strep tagged PJA2 - Δ430-708 | lentiviral | Seczynska et al. | |
| 59 | pMS184 | pKLV-pEF1a-TwinStrep- Δ490-708aa PJA2-pGK-Hygro | expression of Twin-Strep tagged PJA2 - Δ490-708 | lentiviral | Seczynska et al. | |
| 60 | pMS176 | pKLV-pEF1a-TwinStrep- Δ100-540 PJA2-pGK-Hygro | expression of Twin-Strep tagged PJA2 - Δ100-540 | lentiviral | Seczynska et al. | |
| 61 | pMS177 | pKLV-pEF1a-TwinStrep- Δ540-600 PJA2-pGK-Hygro | expression of Twin-Strep tagged PJA2 - Δ540-600 | lentiviral | Seczynska et al. | |
| 62 | pMS186 | pKLV-pEF1a-TwinStrep- Δ490-600 PJA2-pGK-Hygro | expression of Twin-Strep tagged PJA2 - Δ490-600 | lentiviral | Seczynska et al. | |
| 63 | pMS187 | pKLV-pEF1a-TwinStrep- Δ430-600 PJA2-pGK-Hygro | expression of Twin-Strep tagged PJA2 - Δ430-600 | lentiviral | Seczynska et al. | |
| 64 | pMS203 | pKLV-pEF1a-TwinStrep- C634,671A PJA2-pGK-Hygro | expression of Twin-Strep tagged PJA2 - C634A, C671A | lentiviral | Seczynska et al. | |
| 65 | pMS223 | pKLV-pEF1a-TwinStrep-VRP->VAA PJA2-pGK-Hygro | expression of Twin-Strep tagged PJA2 VRP->VAA | lentiviral | Seczynska et al. | |
| 66 | pMS209 | pB-CMVdox-GFP-P2A-iRFP-PJA2-pUbC-rtTA3-IRES-Blast | PJA2 stability reporter | piggyBac transposon | Seczynska et al. | |
| 67 | pMS226 | pB-CMVdox-GFP-P2A-iRFP-VRP->VAA mutant PJA2-pUbC-rtTA3-IRES-Blast | PJA2 stability reporter- VRP->VAA | piggyBac transposon | Seczynska et al. | |
| 68 | pMS227 | pB-CMVdox-GFP-P2A-iRFP-C634,671A PJA2-pUbC-rtTA3-IRES-Blast C634,671A | PJA2 stability reporter - C634,671A | piggyBac transposon | Seczynska et al. | |
| 69 | pMS224 | pcDNA3.1-HA-USP9X | USP9X expression plasmid (Mus musculus) | transient, pcDNA3.1 | Seczynska et al. | |
| 70 | pMS225 | pcDNA3.1-HA-LWL->AAA USP9X | USP9X expression plasmid - LWL->AAA mutant (Mus musculus) | transient, pcDNA3.1 | Seczynska et al. | |
| 71 | pMS232 | pcDNA3.1-HA-C1566A USP9X | USP9X expression plasmid - C1566A mutant (Mus musculus) | transient, pcDNA3.1 | Seczynska et al. | |
| 72 | pMS215 | pcDNA3.1_Flag-PJA2 | PJA2 expression plasmid | transient, pcDNA3.1 | Seczynska et al. | |

| No. | Internal number | Name | Plasmid description | Delivery | Source | Comments |
| --- | --- | --- | --- | --- | --- | --- |
| 73 | pMS216 | pcDNA3.1_Flag-C634A,C671A-PJA2 | PJA2 expression plasmid - C634A/C671A | transient, pcDNA3.1 | Seczynska et al. | |
| 74 | pMS217 | pcDNA3.1_BFP | BFP (control) expression plasmid | transient, pcDNA3.1 | Seczynska et al. | |
| 75 | pMS210 | pCAG-6xHis-Ubiquitin | 6xHis-tagged ubiquitin | transient | Seczynska et al. | |
| 76 | pMS179 | pKLV-pEF1a-BFP-TwinStrep-PJA2-pGK-Hygro | expression of BFP-Twin-Strep tagged PJA2 | lentiviral | Seczynska et al. | |
| 77 | pMS180 | pKLV-pEF1a-BFP-TwinStrep-ΔRING-PJA2-pGK-Hygro | expression of BFP-Twin-Strep tagged PJA2 - ΔRING | lentiviral | Seczynska et al. | |
| 78 | pMS204 | pKLV-pEF1a-BFP-TwinStrep- C634,671A PJA2-pGK-Hygro | expression of BFP-Twin-Strep tagged PJA2 - C634A C671A | lentiviral | Seczynska et al. | |
| 79 | pMS189 | pKLV-pEF1a-BFP-TwinStrep- Δ490-600 PJA2-pGK-Hygro | expression of BFP-Twin-Strep tagged PJA2 - Δ490-600 | lentiviral | Seczynska et al. | |
| 80 | pMS284 | pKLV-EF1a-empty vector-pGK-Hygro | no insert control vector | lentiviral | Seczynska et al. | |
| 81 | pMS190 | pKLV-pEF1a-BFP-TwinStrep- Δ430-600 PJA2-pGK-Hygro | expression of BFP-Twin-Strep tagged PJA2 - Δ430-600 | lentiviral | Seczynska et al. | |
| 82 | pMS279 | pB-CMVdox-BFP-TST-PJA2-pUbC-rtTA3-IRES-Puro | dox-inducible expression of BFP-Twin-Strep tagged PJA2 | piggyBac transposon | Seczynska et al. | |
| 83 | pMS282 | pB-CMVdox-BFP-TST-Δ490-600-PJA2-pUbC-rtTA3-IRES-Puro | dox-inducible expression of BFP-Twin-Strep tagged PJA2 - Δ490-600 | piggyBac transposon | Seczynska et al. | |

**Table S2. sgRNA sequences used in this study.**

| sgRNA target | sgRNA no. | Sequence | Internal number | Type |
|---|---|---|---|---|
| USP9X | sgRNA1 | CATACTATACTCATCGACA | sgRNA28 | CRISPR/Cas9 |
| USP9X | sgRNA2 | ATTCACAAACCTCGACATA | sgRNA29 | CRISPR/Cas9 |
| USP9X | sgRNA3 | AGACTGTCCATCAGGAGCC | sgRNA30 | CRISPR/Cas9 |
| PJA2 | sgRNA1 | GTGGAAGGTAGTAGATACC | sgRNA31 | CRISPR/Cas9 |
| PJA2 | sgRNA2 | GTTCACTACAAATATGCCC | sgRNA32 | CRISPR/Cas9 |
| PJA2 | sgRNA3 | AAAGAAGCTTAGGTCGGGC | sgRNA33 | CRISPR/Cas9 |
| PJA1 | sgRNA1 | CTTCAGGGTACTTTGGCTC | sgRNA44 | CRISPR/Cas9 |
| PJA1 | sgRNA2 | TGATAATGAGGACTATTCC | sgRNA45 | CRISPR/Cas9 |
| PJA1 | sgRNA3 | CTCCTCTTGGTGGTTTGAC | sgRNA46 | CRISPR/Cas9 |
| MOV10 | sgRNA1 | CCGGCAGCTGAACTTAC | sgRNA81 | CRISPR/Cas9 |
| MOV10 | sgRNA2 | AAGTCGCGGTTATAAA | sgRNA82 | CRISPR/Cas9 |
| TASOR | sgRNA1 | ACATACTTAGGTCCAAATGA | sgRNA670 | CRISPR/Cas9 |
| TASOR | sgRNA2 | GTTTCCTTATAAAACAGTGC | sgRNA672 | CRISPR/Cas9 |
| non-targeting | sgRNA1 | GTATTACTGATATTGGTGGG | sgRNA1279 | CRISPR/Cas9 |
| B2M | sgRNA1 | GGCCGAGATGTCTCGCTCCG | sgRNA1280 | CRISPR/Cas9 |
| SAFB | sgRNA1 | ACGGGCTGGAGGAAAACTC | MHsgRNA7 | CRISPR/Cas9 |
| SAFB | sgRNA2 | CCGCAGATCGATCACTCGC | MHsgRNA8 | CRISPR/Cas9 |
| SAFB | sgRNA3 | GAGCTGAGGAAACGGAATG | MHsgRNA9 | CRISPR/Cas9 |
| TAF7 | sgRNA1 | GCTTTCCATAACACAGGGC | MHsgRNA4 | CRISPR/Cas9 |
| TAF7 | sgRNA2 | CAGTAGAGGCATATTCTGG | MHsgRNA5 | CRISPR/Cas9 |
| TAF7 | sgRNA3 | TGAGAAGGGCAGTACAGTC | MHsgRNA6 | CRISPR/Cas9 |
| MPHOSPH8 (MPP8) | sgRNA1 | AGGACTGTCACCTTGGCAG | MH | CRISPR/Cas9 |
| MPHOSPH8 (MPP8) | sgRNA2 | GAAAAATTTGTCGAATCCC | MH | CRISPR/Cas9 |
| MPHOSPH8 (MPP8) | sgRNA3 | CAGGTTGCGGAGGGAGCAA | MH | CRISPR/Cas9 |
| NELFCD | sgRNA1 | GATTGCACATACCACGTGG | MHsgRNA1 | CRISPR/Cas9 |
| NELFCD | sgRNA2 | CCGAGTGGCTCATTCAGAC | MHsgRNA2 | CRISPR/Cas9 |
| NELFCD | sgRNA3 | AGTGGGGCGACGAGGCTGA | MHsgRNA3 | CRISPR/Cas9 |
| DBR1 | sgRNA1 | AGAGTTACCCTATGGTGGC | MHsgRNA19 | CRISPR/Cas9 |
| DBR1 | sgRNA2 | ACCGAGGTGTAAGGATCGG | MHsgRNA20 | CRISPR/Cas9 |
| DBR1 | sgRNA3 | TGACGATACTTGGGCGGCA | MHsgRNA21 | CRISPR/Cas9 |
| WDR74 | sgRNA1 | CGGGCAGTGTCTCTGACCC | MHsgRNA13 | CRISPR/Cas9 |
| WDR74 | sgRNA2 | CCGCCGGTGCCCCAACACA | MHsgRNA14 | CRISPR/Cas9 |
| WDR74 | sgRNA3 | GCAGTGAGCGCCCTGTGTT | MHsgRNA15 | CRISPR/Cas9 |

| sgRNA target | sgRNA no. | Sequence | Internal number | Type |
| --- | --- | --- | --- | --- |
| PSMC4 | sgRNA1 | TGATGTACGCGGACATCGG | MHsgRNA10 | CRISPR/Cas9 |
| PSMC4 | sgRNA2 | CGAATCCAAAGCATCCCGC | MHsgRNA11 | CRISPR/Cas9 |
| PSMC4 | sgRNA3 | GAGGAGATAGGCATCTTGG | MHsgRNA12 | CRISPR/Cas9 |
| PJA2_TSS | sgRNA1 | GTCTCTAGCTTCGGAAGGAG | sgRNA73 | CRISPRi |
| PJA2_TSS | sgRNA2 | GGCCGCTTCGCGTTCGGCGG | sgRNA74 | CRISPRi |
| PJA2_TSS | sgRNA3 | GGAGTTGGAGGCGGAGAAGA | sgRNA75 | CRISPRi |
| NT_TSS | sgRNA1 | GCGTCTCACTGCGTGCTTTG | sgRNA76 | CRISPRi |
| NT_TSS | sgRNA2 | TGCGAATACGCCCACGCGAT | sgRNA77 | CRISPRi |
| NT_TSS | sgRNA3 | GGCCACAGAAGCAGGGACCT | sgRNA78 | CRISPRi |

#### Table S3. Primers used for screen sequencing.

| Name | Sequence | Comments |
| --- | --- | --- |
| **Sequencing on MiSeq with custom primer** | | |
| pKLV_sgRNA_outer_F | GCTTACCGTAACTTGAAAGTATTTCG | PCR 1 |
| pKLV_sgRNA_outer_R | CGAGACTAGTGAGACGTGCTAC | |
| P5-sgRNA_inner_F | AATGATACGGCGACCACCGAGATCTACACTCTCTTGTGGAAAGGACGAAACACCG | PCR2 (XXXXXXX - index) |
| P7-index-sgRNA_inner_R | CAAGCAGAAGACGGCATACGAGAT XXXXXXX GTGACTGGAGTTCAGACGTGTGCTCTTCCGATCT AGGCCACTTGTGTAGCGCCAAG | |
| pKLV_sequencing primer | CTTGTGGAAAGGACGAAACACCG | custom sequencing primer |
| **Sequencing compatible with standard workflow (AVITI sequencing)** | | |
| pKLV_sgRNA_outer_F | GCTTACCGTAACTTGAAAGTATTTCG | PCR 1 |
| pKLV_sgRNA_outer_R | CGAGACTAGTGAGACGTGCTAC | |
| P5-sgRNA_inner_F | AATGATACGGCGACCACCGAGATCTACACTCTTTCCCTACACGACGCTCTTCCGATCTCTTGTGGAAAGGACGAAACACCG | PCR2 (XXXXXXX - index) |
| P7-index-sgRNA_inner_R | CAAGCAGAAGACGGCATACGAGAT XXXXXXX GTGACTGGAGTTCAGACGTGTGCTCTTCCGATCT AGGCCACTTGTGTAGCGCCAAG | |
